# Regulated Subunit Exchange Generates an Alternative RNA Polymerase II Assembly

**DOI:** 10.64898/2026.12.02.770962

**Authors:** Yongpeng Jiang, Jie Huang, Guopeng Wang, Jielin Huang, Shaojie Shi, Yuhui Tian, Boyuan Li, Ning Gao, Xiong Ji

**Author notes:** These authors contributed equally to this work (Yongpeng Jiang, Jie Huang, Guopeng Wang, Jielin Huang).

## Abstract

Eukaryotic RNA polymerases I, II, and III are generally viewed as molecular machines with defined subunit compositions and distinct transcriptional functions. Here, we identify a previously unrecognized RNA polymerase II assembly, termed Pol II^AC^, in which the canonical Pol II subunit RPB3 is replaced by the Pol I/III-shared subunit RPAC1. Cryo-electron microscopy defines the architecture of Pol II^AC^ and captures it as a nascent-RNA-containing elongation complex, while biochemical and genomic analyses support its formation and association with actively transcribed chromatin. Oxidative stress is accompanied by increased RPAC1 association with Pol II, whereas a leukodystrophy-associated RPAC1 mutation impairs Pol II^AC^ formation and alters developmental transcriptional programs. RPAC1 loss or disease-associated mutation promotes RPB3 association with Pol I and Pol III, supporting reciprocal subunit exchange between RNA polymerases. These findings establish subunit exchange as a mechanism of polymerase compositional plasticity and identify alternative polymerase assemblies as a new layer of transcriptional regulation.

**Highlights:**

- RPAC1 replaces RPB3 in Pol II to generate Pol II^AC^
- Cryo-EM at 3.0-Å resolution defines Pol II^AC^ with RPAC1 in an elongation state
- Subunit exchange is reciprocal: RPAC1 loss promotes RPB3 association with Pol I and Pol III
- Oxidative stress and a leukodystrophy-associated RPAC1 mutation regulate Pol II^AC^ assembly

## Introduction

Many multisubunit protein complexes achieve functional diversification through the exchange or combinatorial assembly of alternative subunits, thereby generating molecular assemblies with distinct regulatory properties [1–5]. While eukaryotic RNA polymerases have traditionally been viewed as stable complexes with largely defined subunit compositions [6–13], several exceptions illustrate how altered polymerase composition can expand transcriptional regulation. Eukaryotic RNA polymerases I, II and III comprise 14, 12 and 17 subunits, respectively, and share five conserved core subunits [14–17]. Beyond these canonical enzymes, plants have evolved two specialized polymerases, Pol IV and Pol V, which incorporate plant-specific paralogs of the largest and second-largest catalytic subunits together with ten conserved Pol II subunits. These alternative polymerases mediate small-RNA-directed gene regulation, demonstrating that evolutionary changes in polymerase composition can generate specialized regulatory states [18, 19]. Similarly, Pol III exists in alternative forms containing either RPC7 or its paralog RPC7L, which display distinct expression patterns across developmental and disease contexts [20]. Whether canonical RNA polymerases themselves can undergo regulated subunit exchange to generate alternative assemblies with distinct regulatory properties remains an open question.

RNA polymerase-related disorders are characterized by inherited mutations in ubiquitously expressed Pol I, II, or III subunits that cause surprisingly tissue-specific developmental disorders rather than systemic cell death [21–23]. Although RNA polymerase subunits are constitutively expressed, their stoichiometry relative to one another varies across different tissues and distinct cancer types [24, 25]. RPAC1, also known as POLR1C, is implicated in developmental diseases affecting various tissues [17, 21, 23, 26]. While it is assumed that RPAC1 mutations lead to defects in Pol III transcription of tRNA [22], understanding how these defects result in diverse tissue-related diseases remains challenging. Additionally, the molecular functions of RPAC1 are unclear despite its relevance to diseases. Therefore, investigating the functions of RPAC1 is critical, not only for advancing our fundamental understanding of RNA polymerase subunits but also for gaining insights into disease mechanisms.

Here, we observed that RPAC1, a subunit shared by both Pol I and Pol III, also incorporates into Pol II and replaces RPB3. Oxidative stress promoted the association of RPAC1 with Pol II, which was associated with transcriptional repression. In addition, a leukodystrophy-associated mutation in RPAC1 reduced its integration into Pol II and was associated with increased transcription of genes involved in embryonic morphogenesis. The identification of such exchangeable RNA polymerase subunits indicates that even well-defined complexes like Pols I, II, and III can incorporate structurally analogous subunits. The resulting heterogeneity of the Pol II complex introduces an additional layer of regulatory complexity, which may facilitate the acquisition of specific regulatory features characteristic of Pol I or Pol III.

## Results

### RPAC1 replaces RPB3 to generate an alternative Pol II assembly

In bacteria and archaea, the structural position corresponding to RPB3 in eukaryotic Pol II is occupied by a dedicated subunit within the single RNA polymerase complex. In eukaryotes, however, this structurally analogous position is occupied by two distinct subunits across the three nuclear RNA polymerases: RPAC1, which is shared by Pol I and Pol III, and RPB3, which is specific to Pol II (Figure S1A). Sequence comparison revealed similarities between the RPAC1-Pol III and RPB3-Pol II interaction surfaces (Figure S1B). We previously found that acute degradation of RPB3 in mESCs produced relatively modest transcriptional effects compared with depletion of other Pol II subunits [24, 25]. To investigate the composition of Pol II following acute RPB3 depletion, we performed Pol II chromatin immunoprecipitation-mass spectrometry (ChIP-MS) after 1 h of RPB3 degradation. RPAC1 emerged as the most strongly enriched Pol II interactor under these conditions (Figures 1A-B, Table S1). Consistent with this finding, RPB1 immunoprecipitation followed by immunoblotting of chromatin fractions showed increased association of RPAC1 with RPB1 after RPB3 depletion (Figure 1C).

**Figure 1.**
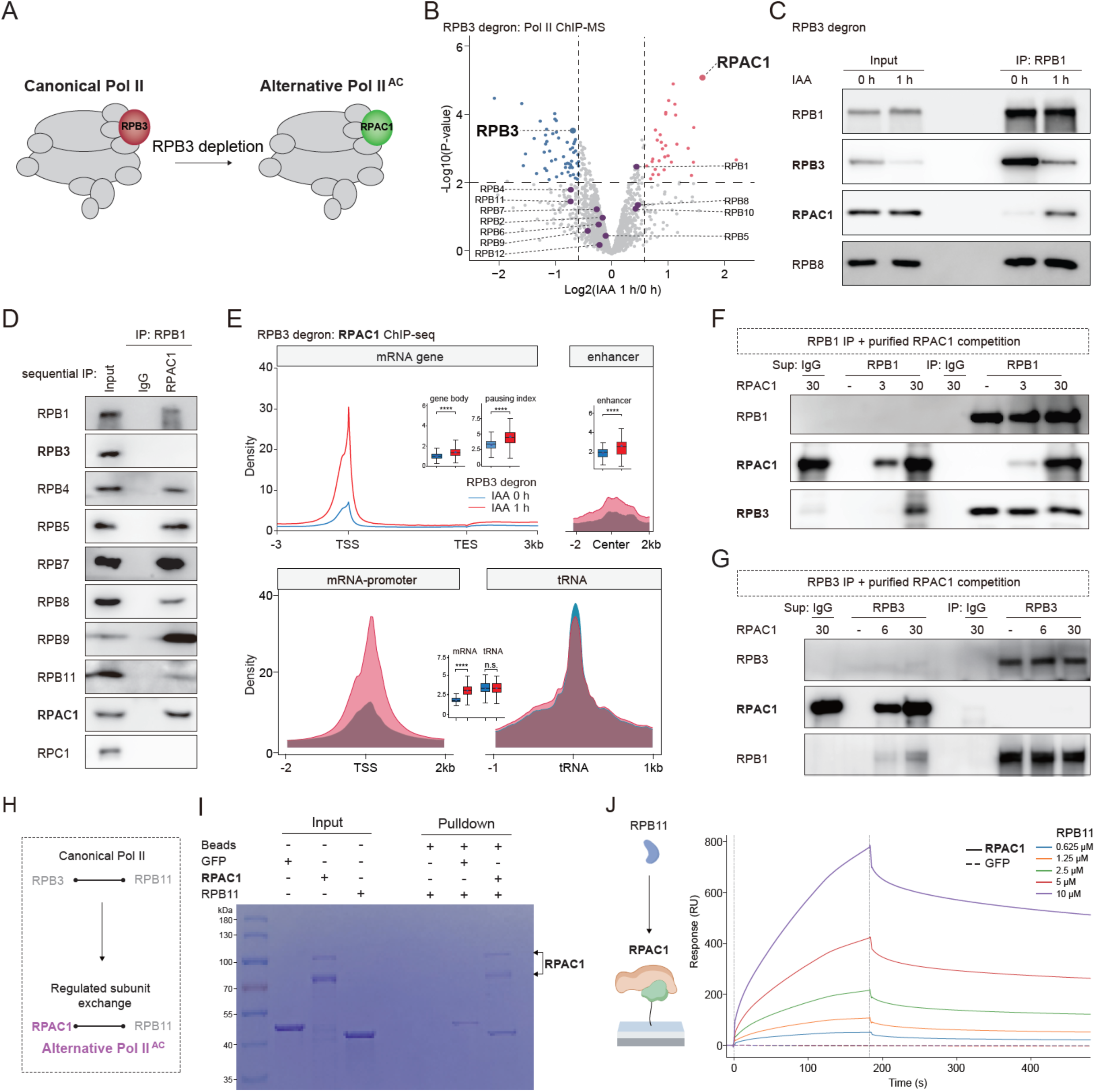
RPAC1 replaces RPB3 to generate an alternative Pol II assembly. A. Schematic model illustrating the incorporation of RPAC1 into Pol II following RPB3 depletion, generating the alternative Pol II assembly Pol II^AC^. B. Volcano plot showing proteins with altered abundance in RPB1-associated complexes following acute RPB3 depletion, as determined by Pol II (RPB1) ChIP-MS. Three biological replicates were analyzed for each condition. RPAC1 showed the strongest enrichment among Pol II-associated proteins following RPB3 depletion. C. Western blot analysis of input and anti-RPB1 immunoprecipitates from native chromatin fractions of RPB3-degron mESCs treated with IAA for 0 or 1 h. RPB8 was analyzed as a positive control. D. Sequential immunoprecipitation of native chromatin fractions from RPB3-degron mESCs treated with IAA for 1 h. Samples were first immunoprecipitated with anti-RPB1 antibody and the resulting immunoprecipitates were subsequently subjected to anti-IgG or anti-RPAC1 immunoprecipitation. Input and immunoprecipitated fractions were analyzed by Western blotting. E. Genome-wide RPAC1 ChIP-seq analysis following acute RPB3 depletion. Spike-in-normalized RPAC1 metagene profiles are shown in control (IAA, 0 h) and RPB3-depleted (IAA, 1 h) cells across active mRNA gene bodies, enhancers, active mRNA promoters and tRNA loci. Insets show the mean ChIP-seq signal for each genomic feature. For active mRNA genes, gene-body occupancy and the pausing index (PI) were additionally quantified. PI was calculated as the ratio of promoter-proximal signal (TSS −30 to +300 bp) to normalized gene-body signal (TSS +300 bp to TES). Statistical significance was assessed using two-sided Wilcoxon rank-sum test (****P < 0.0001, n.s., not significant). F. Competition assay examining the interaction between RPAC1 and RPB1. Native chromatin fractions from mESCs were immunoprecipitated with anti-IgG or anti-RPB1 antibodies. RPB1 immunoprecipitates were incubated with 0, 3 or 30 μM purified RPAC1 for 4 h, whereas IgG immunoprecipitates were incubated with 30 μM RPAC1 for 4 h. Supernatant (Sup) and immunoprecipitate (IP) fractions were analyzed by Western blotting. G. Competition assay examining the interaction with RPB1 between RPAC1 and RPB3. Native chromatin fractions from mESCs were immunoprecipitated with anti-IgG or anti-RPB3 antibodies. RPB3 immunoprecipitates were incubated with 0, 6 or 30 μM purified RPAC1 for 4 h, whereas IgG immunoprecipitates were incubated with 30 μM RPAC1 for 4 h. Supernatant (Sup) and immunoprecipitate (IP) fractions were analyzed by Western blotting. H. RPB3 and RPB11 form a heterodimer in canonical Pol II. Given that RPB3 is replaced by RPAC1 during subunit exchange, we hypothesized that RPAC1 directly interacts with RPB11. I. *In vitro* pull-down assay showing the interaction between His-SUMO-RPAC1-GFP and RPB11-GFP. His-tagged proteins were captured using Ni-NTA beads, and input and pull-down fractions were analyzed by Coomassie Brilliant Blue-stained SDS-PAGE. Both RPAC1-containing bands were identified by mass spectrometry. The upper band corresponds to His-SUMO-RPAC1-GFP, whereas the lower band corresponds to RPAC1-GFP generated by partial removal of the SUMO tag during protein purification and subsequent handling. J. Left, Schematic of the surface plasmon resonance (SPR) assay. RPAC1-GFP was immobilized on a CM5 sensor chip, followed by injection of RPB11 over the immobilized protein surface. Right, representative SPR sensorgrams showing binding of RPB11 to immobilized RPAC1-GFP at the indicated concentrations (0.625, 1.25, 2.5, 5 and 10 μM). GFP immobilized on a corresponding sensor surface was used as a negative control. Association and dissociation phases were monitored for 180 and 300 s, respectively. The equilibrium dissociation constant (K_D) for the RPAC1-GFP-RPB11 interaction was 8.37 ± 0.89 μM (mean ± s.d., n = 3).

RPAC1 is predominantly localized to the nucleolus, consistent with its established association with Pol I [22, 27]. Following RPB3 depletion, however, RPAC1 showed a marked increase in nucleoplasmic localization (Figure S1C). Size-exclusion chromatography further revealed dissociation of multiple Pol III subunits, raising the possibility that these subunits may be redistributed among distinct RNA polymerase complexes under specific conditions (Figure S1D). Sequential immunoprecipitation further enriched RPAC1 together with RPB1 following acute RPB3 depletion, supporting the incorporation of RPAC1 into Pol II complexes (Figure 1D).

We next examined whether RPAC1 associates with genomic regions transcribed by Pol II. RPAC1 ChIP-seq following RPB3 depletion revealed increased RPAC1 occupancy at enhancers, promoters and gene bodies of mRNA genes, whereas occupancy at tRNA loci was not significantly altered (Figures 1E, S1E, Table S2). RPB3 depletion was also associated with an increased pausing index of RPAC1-containing Pol II. The increase in RPAC1 occupancy at mRNA promoters correlated positively with the extent of RPB3 chromatin binding (Figure S1F). To determine whether the increased RPAC1 occupancy at Pol II loci reflected nonspecific mobilization of Pol III machinery, we performed genome-wide RPC1 ChIP-seq under the same conditions. Unlike RPAC1, RPC1 occupancy was reduced across mRNA promoters, enhancers, gene bodies and canonical Pol III-transcribed tRNA loci following RPB3 depletion (Figure S1G). Although baseline RPC1 occupancy was predominantly concentrated at tRNA loci, weak RPC1 signals were also detectable near mRNA promoters, consistent with previous reports that Pol III machinery can localize adjacent to active Pol II promoters [28]. Importantly, RPB3 depletion did not increase RPC1 occupancy at mRNA promoters. These distinct occupancy patterns argue against nonspecific redistribution of Pol III machinery and instead support selective association of RPAC1 with Pol II following RPB3 depletion.

RPAC1 overexpression further increased its association with RPB1 (Figure S1H). To examine whether RPAC1 and RPB3 compete for incorporation into Pol II, we performed reciprocal biochemical competition assays. Addition of purified RPAC1 to RPB1 immunoprecipitates increased association with RPAC1, whereas purified GFP had no effect (Figures 1F, S1I). Addition of purified RPAC1 to RPB3 immunoprecipitates increased the amount of RPB1 released in the supernatant, whereas RPAC1 itself was not detected in the RPB3 immunoprecipitate (Figure 1G). The relatively modest changes in co-precipitated RPB3 or RPB1 likely reflect the high basal abundance of these interactions.

To determine whether RPAC1 could engage the Pol II subunit interface normally occupied by RPB3, we focused on RPB11, a known direct interactor of RPB3 within the Pol II complex (Figure 1H). Purified RPAC1 pulled down RPB11 in *in vitro* binding assays, whereas GFP did not (Figures 1I, S1J). Surface plasmon resonance further demonstrated a concentration-dependent interaction between RPAC1 and RPB11, with no detectable binding of RPB11 to immobilized GFP. The equilibrium dissociation constant for the RPAC1-RPB11 interaction was 8.37 ± 0.89 μM (Figure 1J). Although this binary interaction is relatively weak, assembly of a multisubunit polymerase complex is expected to be supported by cooperative interactions among multiple subunits. Together, these data imply that RPAC1 can associate with the Pol II core and replace RPB3 following acute RPB3 depletion, generating an alternative Pol II assembly, which we term Pol II^AC^ (Pol II Alternative Complex).

### Structural basis of RPAC1 incorporation into an alternative Pol II assembly

To define the structural basis of RPAC1 incorporation into Pol II, we used RPB3-degron mESCs carrying a CRISPR-engineered C-terminal Strep tag on RPB1 for affinity purification. Following acute RPB3 depletion, chromatin-associated Pol II complexes were purified through Strep-tagged RPB1. The purified material contained a mixture of canonical Pol II and Pol II^AC^ complexes (Figure 2A). Mass spectrometry analysis of this mixed Pol II preparation identified components of the general transcription machinery, including Integrator complex, general transcription factors (GTFs), elongation factors such as the Elongin and FACT complexes, and termination factors including the CstF complex (Figure 2B). These findings indicate that RPB1-containing Pol II complexes isolated following RPB3 depletion remain associated with diverse components of the transcription machinery.

**Figure 2.**
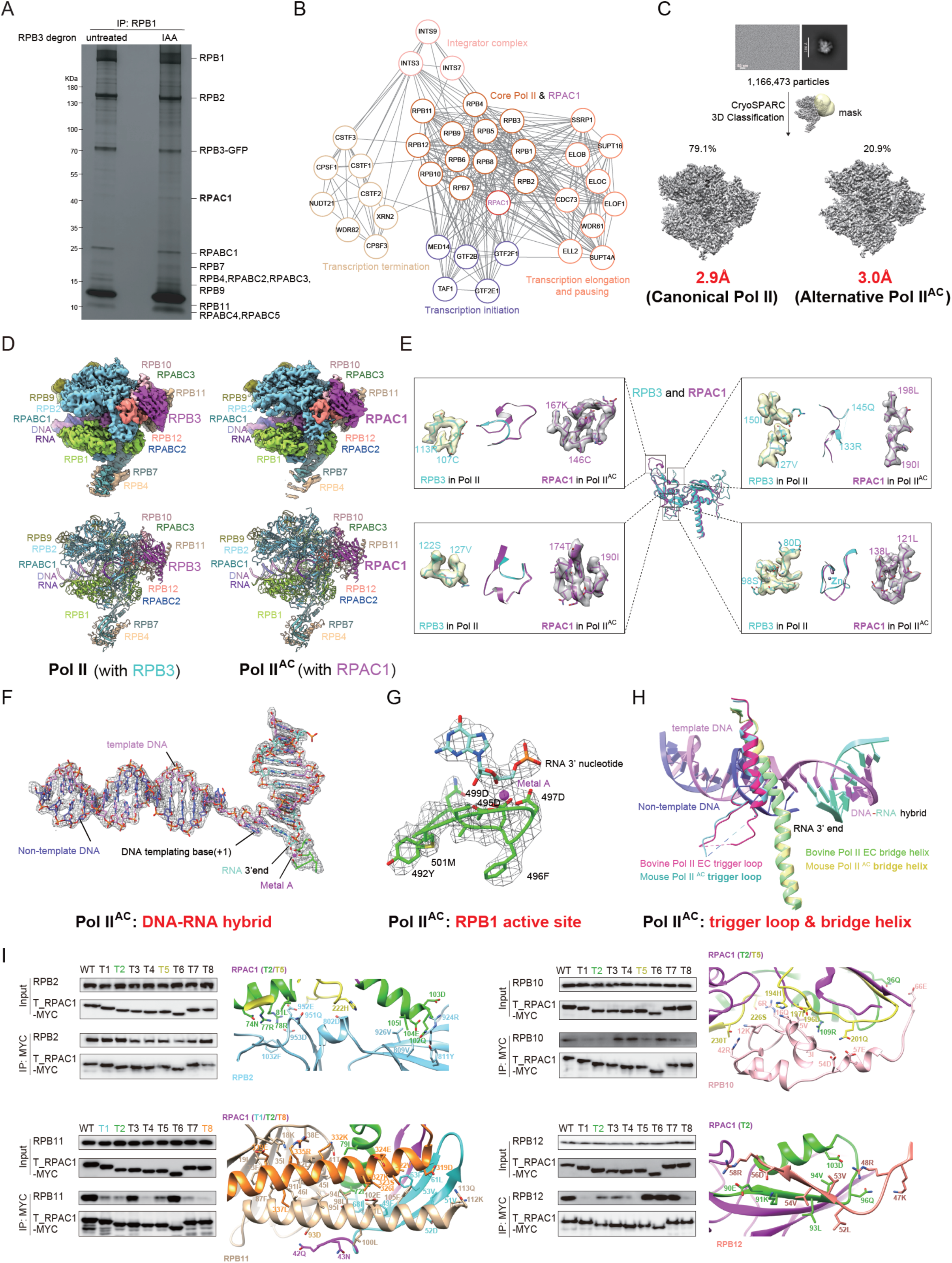
Cryo-EM structure reveals the architecture of Pol II^AC^. A. Silver-stained SDS-PAGE analysis of endogenous RPB1-containing complexes affinity-purified through Strep-tagged RPB1 from RPB3-degron mESCs before (untreated) and after IAA treatment (IAA). The purified material contains canonical Pol II and alternative Pol II^AC^ complexes. Identified subunits are indicated on the right; the alternative subunit is highlighted in bold type. Molecular mass markers are shown on the left. B. Proteins co-purified with endogenous RPB1-containing complexes after RPB3 depletion were identified by mass spectrometry. Nodes represent identified proteins and are color-coded according to functional category. Edges represent known or predicted protein-protein interactions retrieved from the STRING database (v12.0). C. Overview of the cryo-EM workflow used to reconstruct canonical Pol II and Pol II^AC^ from endogenous RPB1-containing complexes. Representative raw micrograph (top left), 2D class averages (top right) and refined cryo-EM density maps of canonical Pol II and Pol II^AC^ (bottom) are shown. The percentages of particle populations represent cryo-EM classification fractions and do not reflect the relative abundance of canonical Pol II and Pol II^AC^ in cells. D. Cryo-EM analysis of endogenous RPB1-containing complexes purified from mESCs following acute RPB3 depletion. Two major structures were resolved: canonical Pol II (left), showing density corresponding to RPB3 but not RPAC1, and Pol II^AC^ (right), showing density corresponding to RPAC1 but not RPB3. E. Structural comparison of four regions distinguishing RPB3 in canonical Pol II from RPAC1 in Pol II^AC^. The corresponding subunit-specific structural features are highlighted. F. Representative cryo-EM density of Pol II^AC^ overlaid with the refined atomic model at the active site. Template DNA, non-template DNA, RNA and RPB1 are shown in hot pink, medium blue, aquamarine and lime, respectively. Catalytic metal ion A is highlighted in magenta, and the 3′-terminal nucleotide of the RNA is indicated. G. Cryo-EM density and corresponding atomic model of the active-site aspartate loop in Pol II^AC^, together with catalytic metal ion A and the 3′-terminal nucleotides of the RNA transcript. H. Structural comparison of the trigger loop and bridge helix of Pol II^AC^ with those of the bovine Pol II elongation complex (EC). The bovine Pol II EC structure was superimposed onto the mouse Pol II^AC^ structure using RPB1 for alignment. The trigger loop of bovine Pol II EC is shown in deep pink and the corresponding region of Pol II^AC^ in cyan. The bridge helix of bovine Pol II EC is shown in pale green and the corresponding region of Pol II^AC^ in khaki. I. Validation of RPAC1 interaction interfaces identified by cryo-EM. Left, Western blot analysis of input and anti-MYC immunoprecipitates from 293T cells co-expressing wild-type (WT) RPAC1 or the indicated RPAC1 truncation mutants with myc tag (T_RPAC1-MYC) together with RPB2-, RPB10-, RPB11- or RPB12-Flag, respectively. Three biological replicates were performed. Right, corresponding cryo-EM structures showing the interaction interfaces between RPAC1 and RPB2, RPB10, RPB11 and RPB12. RPAC1 truncations are color-coded to match the corresponding regions in the structures.

We further analyzed the purified chromatin-associated Pol II complexes by cryo-EM (see Methods). Although RPAC1 and RPB3 occupy analogous positions within their respective RNA polymerase complexes, they contain distinct structural features in several regions. Three-dimensional classification resolved two major particle populations. The larger population, comprising 79.1% of classified particles, yielded a 2.9-Å reconstruction of canonical Pol II (Figures 2C, S2A-K, Table S3). The resulting canonical Pol II structure closely matched previously reported mammalian Pol II structures [29, 30], validating the quality of the reconstruction. The second population, comprising 20.9% of classified particles, yielded a 3.0-Å reconstruction of Pol II^AC^. The RPAC1 density occupied the position normally occupied by RPB3, establishing that Pol II^AC^ represents an alternative core assembly rather than an accessory association. Direct comparison of the well-resolved densities corresponding to RPB3 and RPAC1 revealed four prominent subunit-specific structural features (Figures 2D-E), providing structural evidence for RPAC1 incorporation into the Pol II complex.

We next examined whether incorporation of RPAC1 alters the catalytic architecture of Pol II. The Pol II^AC^ reconstruction contained a DNA-RNA hybrid within the RPB1 active centre, with the template DNA at the +1 position, the 3′ end of the nascent RNA and metal ion A clearly resolved (Figure 2F). Metal ion A was coordinated by the RPB1 aspartate loop comprising D495, D497 and D499 (Figure 2G), consistent with the canonical Pol II catalytic centre. The active-site architecture of Pol II^AC^ closely resembled that of previously reported mammalian Pol II structures [30]. Moreover, direct comparison with the published bovine Pol II elongation complex revealed strong structural alignment of the catalytic regions, including the trigger loop and bridge helix, in both canonical Pol II and Pol II^AC^ (Figure 2H) [30]. Cryo-electron microscopy revealed that Pol II^AC^ adopts the overall architecture of canonical Pol II, with RPAC1 replacing RPB3 at the corresponding subunit position. Notably, the reconstruction captured Pol II^AC^ with nascent RNA in an elongation-state configuration, arguing against its representing merely an assembly intermediate.

To further validate the architecture of Pol II^AC^, we systematically dissected RPAC1 domains and examined their interactions with RPB2, RPB10, RPB11 and RPB12, which showed prominent contacts with RPAC1 in the structure. Deletion of the corresponding interaction regions disrupted these protein-protein interactions in cells (Figure 2I), providing orthogonal support for the structural model. Some deletion regions affected protein interactions despite lacking obvious hydrogen-bonding or other stabilizing contacts in the resolved Pol II^AC^ structure. Such effects may reflect conformational dynamics that are not captured by a static structure or the involvement of these regions in Pol II assembly or biogenesis.

### Dynamic regulation of RPAC1 incorporation into Pol II

We next asked whether Pol II^AC^ assembly is dynamically regulated under acute stress conditions. RPB1 immunoprecipitation under glucose deprivation, hydrogen peroxide (H₂O₂) exposure and heat-shock conditions revealed an increase in the association of RPAC1 with RPB1 following oxidative stress among the conditions tested (Figures 3A-B). This observation is reminiscent of the oxidant-dependent regulation of archaeal RNA polymerase assembly, in which a 4Fe-4S cluster in the D subunit, a structural homologue of RPB3, has been implicated in polymerase assembly [31]. RPAC1 mutants with reduced Pol II incorporation showed attenuated growth inhibition upon H₂O₂ treatment compared with wild-type or T64-RPAC1, which retain Pol II incorporation (Figures S3A-C), linking Pol II^AC^ incorporation to the cellular response to oxidative stress. Whether Pol II^AC^ directly contributes to stress adaptation remains to be determined.

**Figure 3.**
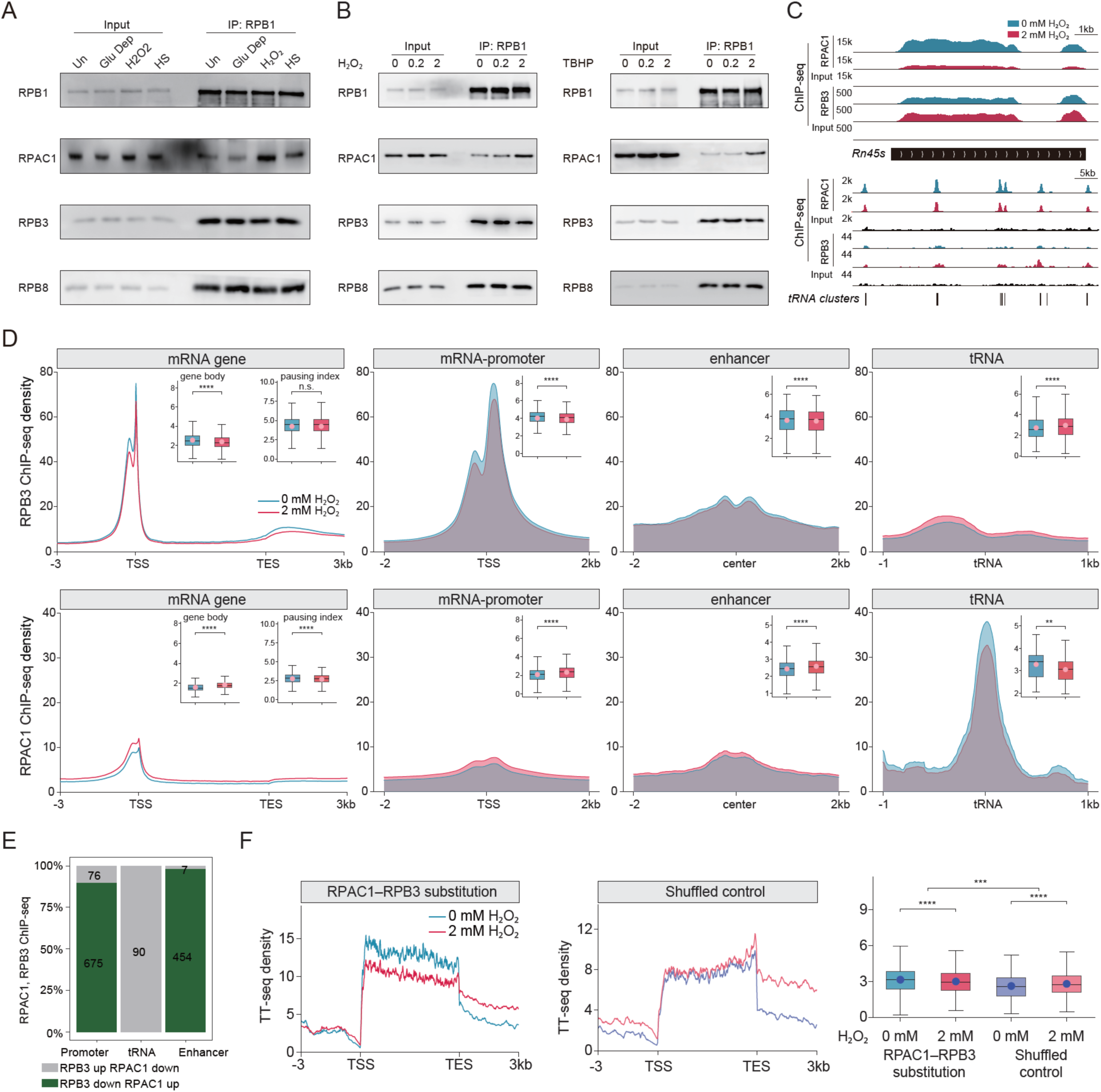
Regulation of Pol II^AC^ assembly under oxidative stress. A. Western blot analysis of input and anti-RPB1 immunoprecipitates from native chromatin fractions of mESCs under untreated conditions (Un) or following glucose deprivation for 12 h (Glu Dep), treatment with 2 mM hydrogen peroxide (H₂O₂) for 30 min, or heat shock at 42 °C for 30 min (HS). B. Western blot analysis of input and anti-RPB1 immunoprecipitates obtained from native chromatin fractions in mESCs under 0, 0.2, 2 mM hydrogen peroxide (left) or oxidant tert-butyl hydroperoxide (TBHP, right) treatment for 30 min, respectively. RPB8 was examined as positive control. C. Genome browser track at the 39,840,997-39,850,829 region on chromosome 17 (up) and the 23,260,319-23,329,366 region on chromosome 13 (bottom). RPAC1 and RPB3 ChIP-seq were performed in mESCs under 0 and 2 mM hydrogen peroxide treatment for 30 min, and the input is shown in the bottom panel, respectively. D. Genome-wide RPB3 and RPAC1 ChIP-seq analysis following 30 min treatment with 0 or 2 mM hydrogen peroxide (H₂O₂). Metagene profiles are shown for active mRNA gene bodies, active mRNA promoters, enhancers and tRNA loci. Insets show quantification of the mean ChIP-seq signal for each genomic feature. For active mRNA genes, gene-body signal and the pausing index (PI) were additionally quantified. PI was calculated as the ratio of promoter-proximal signal (TSS −30 to +300 bp) to normalized gene-body signal (TSS +300 bp to TES). Statistical significance was assessed using two-sided Wilcoxon rank-sum test (****P < 0.0001, **P < 0.01, n.s., not significant). E. Stacked bar charts showing reciprocal redistribution of RPAC1 and RPB3 at mRNA promoters, tRNA loci and enhancers. Green indicates increased RPAC1 occupancy accompanied by decreased RPB3 occupancy, whereas grey indicates increased RPB3 occupancy accompanied by decreased RPAC1 occupancy. F. TT-seq analysis of mRNA genes showing reciprocal RPAC1/RPB3 redistribution (left) and a length- and expression-matched shuffled gene set (middle) in mESCs treated with 0 or 2 mM H₂O₂ for 30 min. Right, Quantification of gene-body TT-seq signal under each condition. Statistical significance was assessed using a two-sided Wilcoxon rank-sum test (****P < 0.0001, ***P < 0.001).

To examine the genomic consequences of oxidative stress, we performed RPAC1 and RPB3 ChIP-seq following H₂O₂ treatment. At representative Pol I- and Pol III-transcribed loci, including the Rn45s rRNA locus and tRNA clusters, H₂O₂ treatment reduced RPAC1 occupancy while increasing RPB3 occupancy (Figure 3C). Metagene analysis revealed a modest reduction in RPB3 occupancy at enhancers and promoter-proximal regions, with little change in the pausing index, whereas RPAC1 occupancy increased modestly at these regions, accompanied by a slight reduction in its pausing index (Figure 3D). Notably, at tRNA loci, RPB3 and RPAC1 occupancy changed in opposite directions, with increased RPB3 and decreased RPAC1 occupancy, consistent with reciprocal redistribution between the two subunits (Figures 3D-E). Regions showing increased RPAC1 and decreased RPB3 occupancy were predominantly associated with mRNA promoters and enhancers (Figure 3E). Analysis of TT-seq data further indicated reduced nascent transcription of these genes following transient H₂O₂ exposure compared with a length- and expression-matched shuffled gene set (Figure 3F). The increased TT-seq signal downstream of transcription termination sites following H₂O₂ treatment was consistent with transcriptional readthrough. These data indicate that oxidative stress is accompanied by redistribution of RPAC1 and RPB3 at actively transcribed regions, consistent with enhanced incorporation of RPAC1 into Pol II.

### A disease-associated RPAC1 mutation disrupts Pol II^AC^ assembly and alters developmental transcriptional programs

RPAC1 variants have been linked to leukodystrophy in the DisGeNET database (Table S4) [21, 22, 32–35]. To investigate whether disease-associated RPAC1 variants affect alternative polymerase assembly, we established degron-rescue systems in which endogenous RPAC1 could be acutely depleted and replaced with mutant RPAC1 proteins. Western blotting confirmed efficient restoration of RPAC1 protein levels in the rescue cell lines following endogenous RPAC1 degradation (Figure 4A), allowing endogenous RPAC1 to be acutely depleted within 1 h of IAA treatment while protein levels were maintained by the pre-expressed wild-type or mutant RPAC1 variants, thereby minimizing secondary effects. Although RPAC1 is known as a shared subunit of Pol I and Pol III and has primarily been implicated in diseases affecting these polymerases [22], our identification of RPAC1 incorporation into Pol II raised the possibility that disease-associated variants could also perturb the alternative Pol II assembly. Single-cell transcriptomic analysis revealed differential tissue expression of RPAC1 and RPB3, suggesting developmental contexts in which regulated subunit exchange may be relevant (Figures S4A-D).

**Figure 4.**
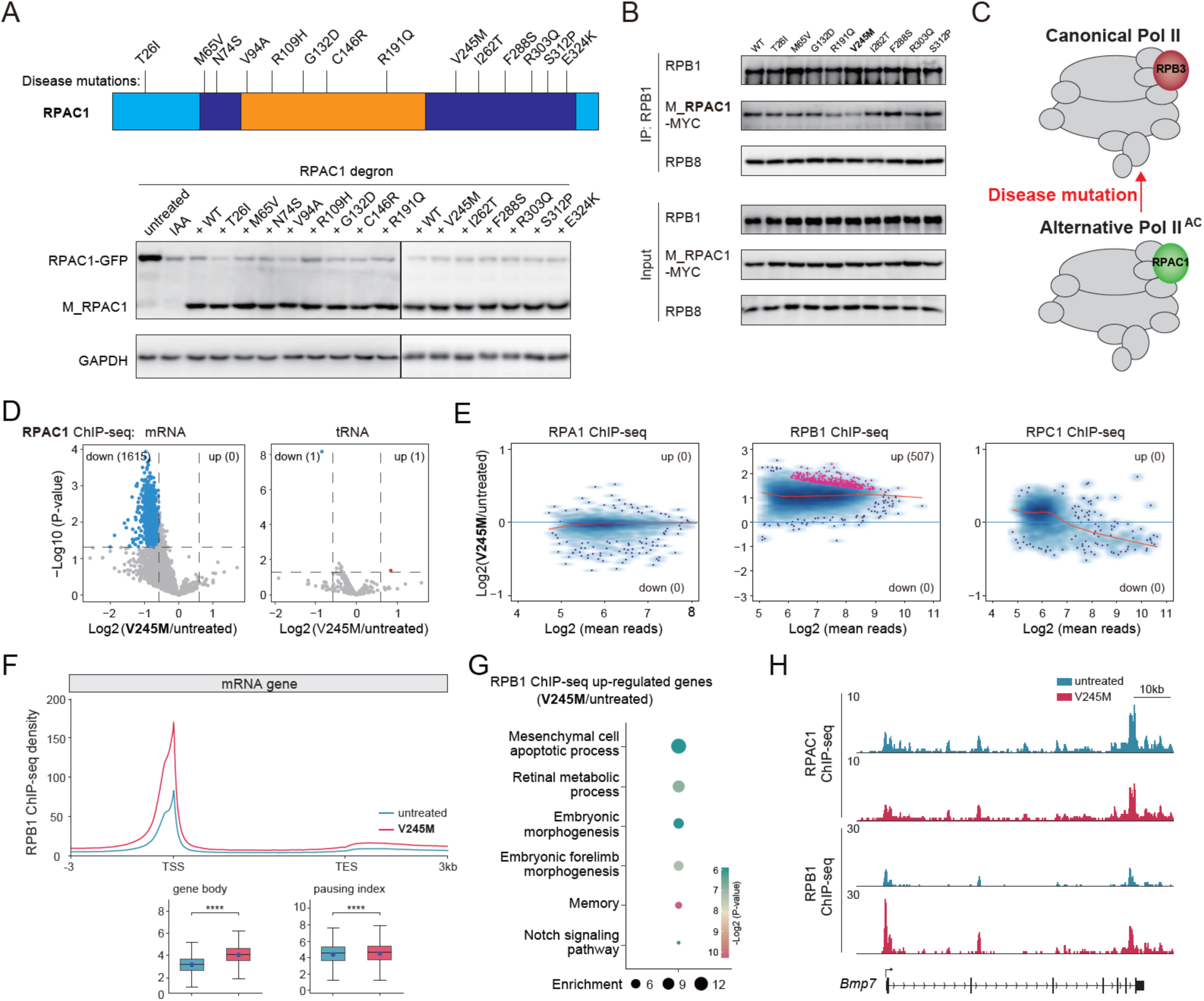
A disease-associated RPAC1 mutation perturbs Pol II^AC^ assembly and alters developmental transcriptional programs. A. Schematic of RPAC1 showing the positions of disease-associated point mutations linked to leukodystrophy. Wild-type RPAC1 or the indicated mutant proteins were stably expressed in RPAC1-degron mESCs, followed by IAA treatment to deplete endogenous RPAC1. Western blot analysis using an endogenous RPAC1 antibody confirmed comparable protein levels of wild-type and mutant RPAC1 (M_RPAC1). GAPDH was used as a loading control. B. Western blot analysis of input and anti-RPB1 immunoprecipitates from RPB3/RPAC1 double degrons (D_degron) mESCs stably expressing MYC-tagged wild-type or disease-associated RPAC1 mutants (M_RPAC1-MYC). Cells were treated with IAA to deplete endogenous RPB3 and RPAC1. RPB1, MYC and RPB8 were detected by Western blotting; RPB8 served as a positive control. Three biological replicates were performed. C. Schematic model illustrating how disease-associated RPAC1 mutations can impair RPAC1 incorporation into Pol II and thereby disrupt formation of the alternative Pol II assembly Pol II^AC^. D. Volcano plots showing differential RPAC1 ChIP-seq signal at active mRNA genes and tRNA loci between V245M_RPAC1-rescued mESCs treated with IAA (V245M_RPAC1) and untreated RPAC1-degron mESCs (untreated_RPAC1). Differentially enriched genes were defined using DESeq2 with P-Value < 0.05 and |fold change| > 1.5. Untreated controls represent RPAC1-degron cells cultured without IAA. WT-RPAC1 rescue cells were comparable to untreated cells in protein occupancy and transcriptional output, supporting untreated cells as a reference baseline for the rescue experiments. E. MA plots showing differential ChIP-seq signal for RPA1, RPB1 and RPC1 at their respective binding sites in V245M_RPAC1-rescued cells compared with untreated RPAC1-degron cells. F. Genome-wide RPB1 ChIP-seq analysis in V245M_RPAC1 mutant cells. Spike-in-normalized RPB1 metagene profiles are shown across active mRNA gene bodies in untreated RPAC1-degron mESCs (untreated_RPAC1) and V245M_RPAC1-rescued cells (V245M_RPAC1). Insets show quantification of gene-body signal and the pausing index for the same gene set. Statistical significance was assessed using a two-sided Wilcoxon rank-sum test (****P < 0.0001). G. Gene Ontology (GO) enrichment analysis of genes showing altered transcriptional occupancy in V245M_RPAC1 mutant cells. Bubble size represents enrichment, and color indicates −log2 (P value). H. Genome browser ChIP-seq track at the 172,859,728-172,948,269 region on chromosome 2 in untreated and V245M_RPAC1 conditions.

We therefore introduced a panel of disease-associated RPAC1 variants into mESCs carrying double degrons for RPAC1 and RPB3 and examined their association with the three RNA polymerases following acute depletion of the endogenous subunits. Among the variants tested, V245M showed a marked reduction in association with RPB1, whereas its association with Pol I- and Pol III-associated subunits was largely preserved (Figures 4B, S4E). Consistent with this selective defect, RPAC1 ChIP-seq revealed a pronounced loss of RPAC1 occupancy at mRNA genes, with 1,615 sites showing decreased occupancy, whereas occupancy at tRNA loci was largely unchanged, with only one site decreased and one increased (Figures 4C-D). In contrast, V245M altered RPB1 occupancy without comparable changes in RPA1 or RPC1 occupancy (Figure 4E). Together, these findings support a preferential defect in RPAC1 association with the Pol II transcriptional machinery and impaired formation or function of the alternative Pol II assembly, while largely preserving its association with Pol I and Pol III.

We next examined the transcriptional consequences of the V245M mutation. Metagene analysis revealed increased Pol II occupancy at promoter-proximal regions and across gene bodies in V245M_RPAC1 mutant cells, accompanied by a modest increase in the Pol II pausing index (Figure 4F). Genes showing increased Pol II occupancy were enriched for functions related to memory, mesenchymal cell apoptosis and embryonic morphogenesis (Figure 4G). For example, BMP7, a regulator of embryonic development, was among the genes showing increased Pol II occupancy in V245M_RPAC1 mutant cells [36] (Figure 4H). These findings indicate that disruption of RPAC1 incorporation into Pol II is accompanied by altered transcriptional regulation of developmental gene programs.

### RPB3 associates with Pol I and Pol III following RPAC1 depletion or disease-associated mutation

We next asked whether reciprocal subunit exchange could also occur. Following acute RPAC1 depletion, we performed RPB3 ChIP-seq to determine whether RPB3 could associate with Pol I- or Pol III-transcribed loci. RPB3 occupancy increased at tRNA loci following RPAC1 depletion, whereas a modest decrease was observed at mRNA-associated regions (Figure 5A). Genome-browser analysis further revealed increased RPB3 occupancy at an rRNA locus (Figure 5B). Consistent with these genomic changes, RPB3 overexpression enhanced its association with RPC1 (Figure 5C), whereas RPAC1 depletion increased the interactions of RPB3 with both RPC1 and RPA1 (Figures 5D-E), suggesting that the potential for reciprocal association of these related subunits extends across multiple nuclear RNA polymerases. By contrast, acute depletion of RPB9 or RPB11 did not appreciably increase the association of either subunit with its Pol III counterpart, RPC11 or RPAC2, respectively (Figure S4F), arguing against nonspecific redistribution of Pol II subunits following acute subunit depletion. We next examined whether RPB3 could directly engage Pol I/III complexes. Addition of purified RPB3 to RPC1 immunoprecipitates increased association of RPB3 with RPC1-containing complexes (Figure 5F). ChIP-qPCR at a representative tRNA locus further showed reciprocal changes in RPAC1 and RPB3 occupancy following RPAC1 depletion and expression of selected RPAC1 mutants (Figure 5G). Consistent with these findings, immunoprecipitation of RPA1 or RPC1 co-precipitated RPB3 but not RPB1 (Figure S4G). We next examined an independent disease-associated RPAC1 variant, C146R, to determine whether pathogenic disruption of RPAC1 could also alter reciprocal subunit distribution. ChIP-seq analysis of RPAC1 and RPB3 in wild-type and leukodystrophy-associated C146R RPAC1 variant mESCs revealed reduced RPAC1 occupancy accompanied by increased RPB3 occupancy at tRNA loci in mutant cells (Figure S4H). These changes are consistent with reciprocal redistribution of RPAC1 and RPB3 at Pol III-transcribed loci. Together, these findings indicate that loss or mutation of RPAC1 alters the distribution of related polymerase subunits across nuclear RNA polymerases, suggesting that regulated subunit interchange may represent a broader mechanism underlying polymerase compositional flexibility.

**Figure 5.**
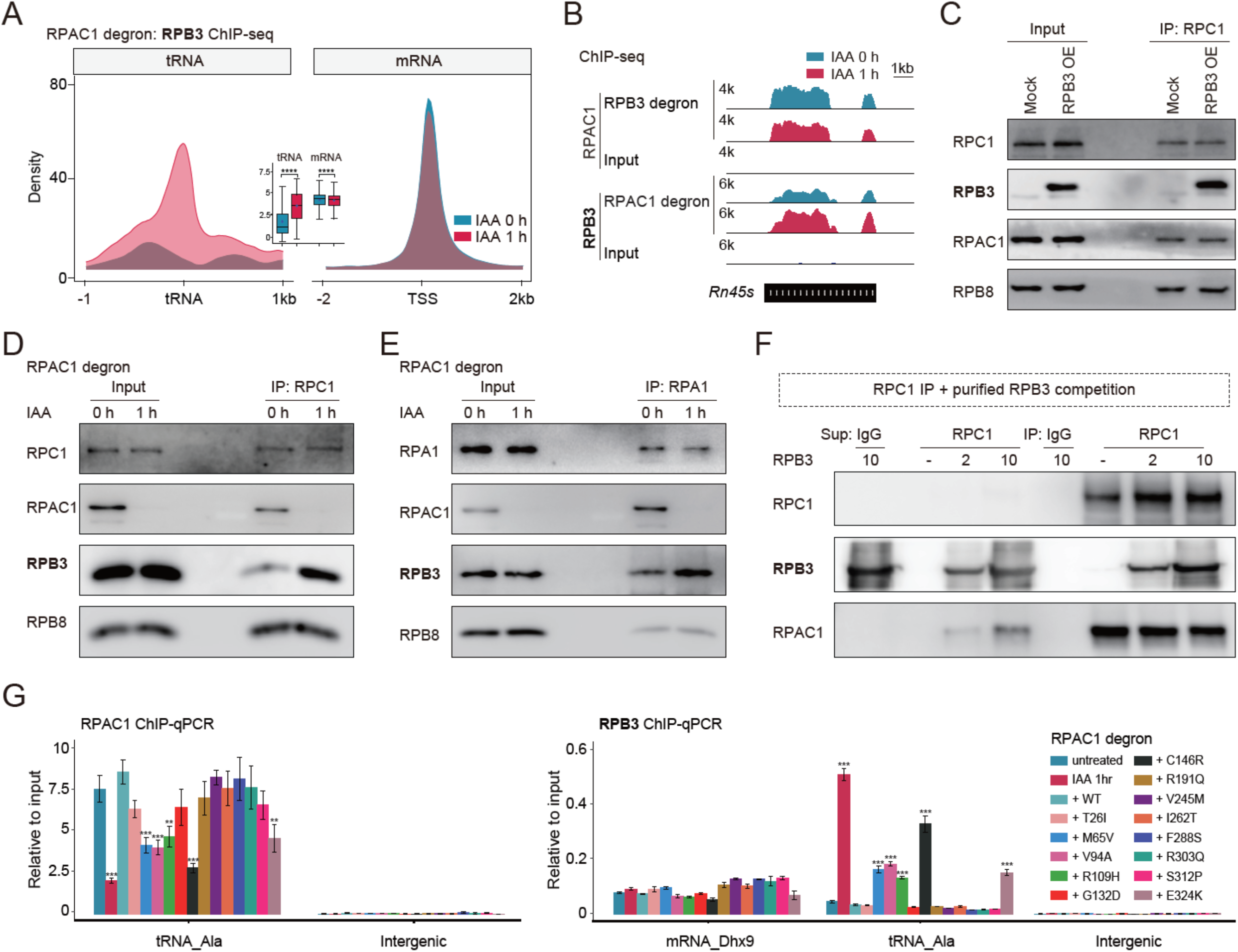
RPB3 association with Pol I and Pol III suggests reciprocal subunit exchange. A. Metagene profiles and quantification of RPB3 ChIP-seq signal at the transcription start sites (TSSs) of active tRNA loci (N = 240 loci, left) and mRNA genes (N = 7,935 loci, right) associated with RPB3 or RPAC1 binding in RPAC1-degron mESCs treated with IAA for 0 or 1 h. Statistical significance was assessed using a two-sided Wilcoxon rank-sum test (****P < 0.0001). B. Genome-browser tracks showing RPAC1 ChIP-seq signal in RPB3-degron mESCs and RPB3 ChIP-seq signal in RPAC1-degron mESCs before and after 1 h of IAA treatment at the indicated region. RPB3 occupancy at the ribosomal RNA locus increased following RPAC1 depletion, whereas RPAC1 occupancy showed little change following RPB3 depletion. C. 293T cells were transfected with an RPB3-Flag expression plasmid driven by the CMV promoter (RPB3 OE) or an empty vector (Mock) for 24 h. Native chromatin fractions were subjected to anti-RPC1 immunoprecipitation and analyzed by Western blotting. D. Western blot analysis of input and anti-RPC1 immunoprecipitates from native chromatin fractions of RPAC1-degron mESCs treated with IAA for 0 or 1 h. E. Western blot analysis of input and anti-RPA1 immunoprecipitates from native chromatin fractions of RPAC1-degron mESCs treated with IAA for 0 or 1 h. F. Competition assay examining the interaction between RPB3 and RPC1. Native chromatin fractions from mESCs were immunoprecipitated with anti-IgG or anti-RPC1 antibodies. RPC1 immunoprecipitates were incubated with 0, 2 or 10 μM purified RPB3 protein for 4 h, whereas IgG immunoprecipitates were incubated with 10 μM RPB3 for 4 h. Supernatant (Sup) and immunoprecipitate (IP) fractions were analyzed by Western blotting. G. ChIP-qPCR analysis of RPAC1 (left) and RPB3 (right) occupancy at representative tRNA, mRNA and intergenic loci. RPAC1 occupancy was measured at the tRNA-Ala and intergenic negative-control loci, and RPB3 occupancy at the Dhx9 mRNA, tRNA-Ala and intergenic loci, in RPAC1-degron mESCs before and after 1 h of IAA treatment and in cells rescued with wild-type or mutant RPAC1 under IAA treatment. ChIP enrichment was normalized to 5% input. Two technical replicates were analyzed for each of two biological replicates. Statistical significance was assessed using two-tailed Student’s t-test (***P < 0.001, **P < 0.01). Note: RPB3 occupancy at the Dhx9 mRNA locus is enriched relative to intergenic regions. However, the very high RPB3 signal at tRNA loci after RPAC1 depletion makes the Dhx9 enrichment appear less pronounced on the same scale.

## Discussion

Our findings reveal that regulated exchange of related core subunits can generate alternative RNA polymerase assemblies. RPB3-RPAC1 exchange generates Pol II^AC^, in which the canonical Pol II subunit RPB3 is replaced by the Pol I/III-shared subunit RPAC1, while perturbation of either subunit alters its association with Pol I and Pol III components, suggesting that subunit exchange may represent a broader mechanism for diversifying nuclear RNA polymerase composition (Figure 6).

**Figure 6.**
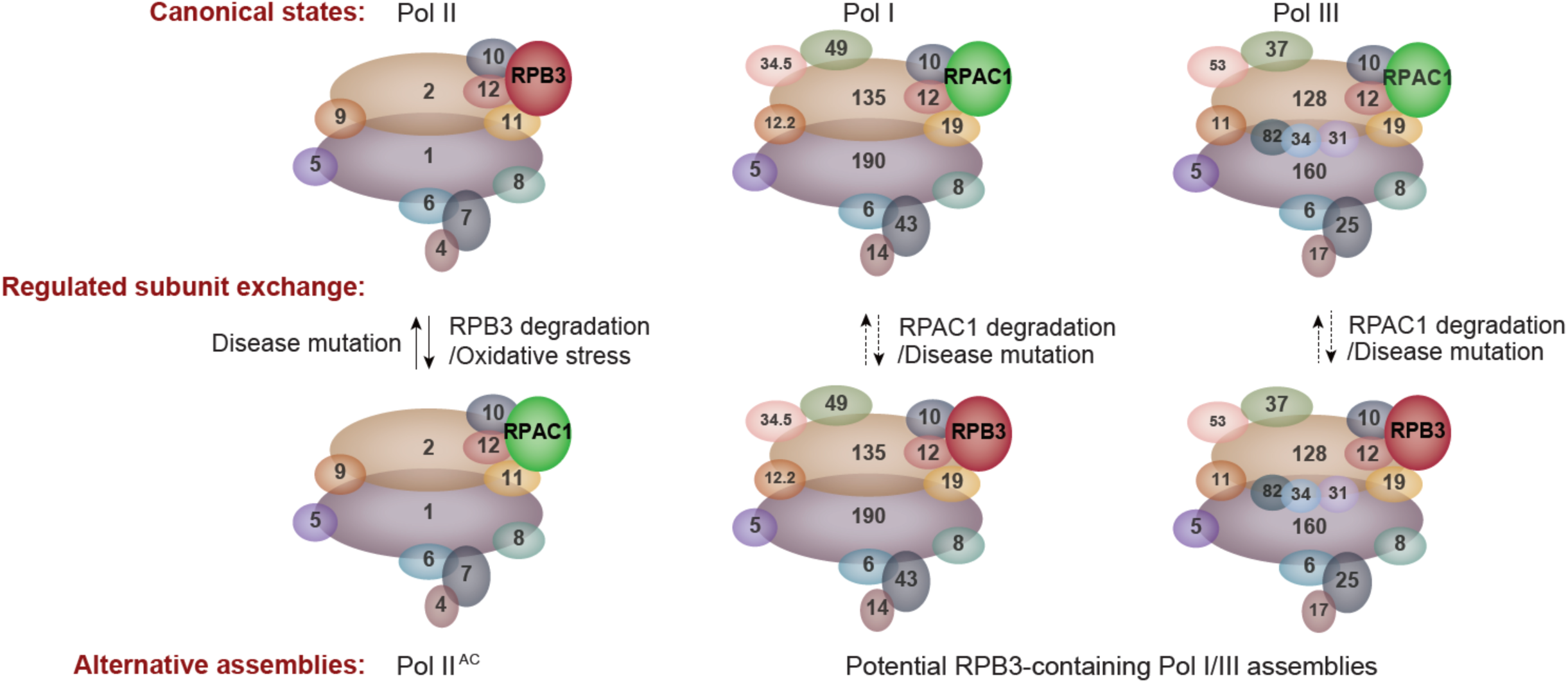
Model illustrating potential reciprocal subunit exchange among nuclear RNA polymerases. RPB3 may associate with Pol I- and Pol III-containing complexes, analogous to RPAC1 incorporation into Pol II to generate Pol II^AC^. Subunit exchange is regulated by oxidative stress, disease-associated mutations, or subunit depletion. The dashed-line portions of the schematic were not fully validated in this study. In the schematics, the numbers indicate the RNA polymerase subunit numbers and the approximate molecular weights of the corresponding subunits in kilodaltons (kDa).

Several lines of evidence support the view that Pol II^AC^ represents a bona fide alternative Pol II assembly rather than a transient assembly intermediate. Cryo-electron microscopy revealed that RPAC1 occupies the position normally occupied by RPB3 while preserving the overall architecture of the Pol II core. Notably, Pol II^AC^ was captured in a nascent-RNA-containing elongation state, arguing against its representing merely an assembly intermediate. Biochemical analyses further suggested the incorporation of RPAC1 into the Pol II complex, while genomic analyses showed that RPAC1-containing Pol II associates with actively transcribed chromatin. Together, these findings support Pol II^AC^ as a transcriptionally engaged alternative Pol II assembly.

Our experimental strategy also provides a framework for capturing alternative polymerase assemblies that may otherwise be difficult to detect. Acute depletion of RPB3 shifts the equilibrium away from canonical Pol II and increases the relative abundance of RPAC1-containing complexes, facilitating their structural characterization. This approach is conceptually analogous to trapping transient conformational or assembly states in structural biology. Importantly, the Pol II^AC^ reconstruction at 3.0 Å resolution reveals well-defined subunit interfaces and ordered molecular interactions, arguing against nonspecific aggregation or an aberrant assembly state. The disease-associated V245M variant, which preferentially impairs RPAC1 association with Pol II, provides an additional genetic perturbation with which to interrogate the biological properties of Pol II^AC^. Future approaches that selectively perturb or capture Pol II^AC^ will help define its biological functions across cellular contexts.

One region that differs substantially between RPAC1 and RPB3 corresponds to RPB3 residues 74-138, a region implicated in interactions with transcriptional and RNA-metabolic factors [37, 38]. Such differences could provide alternative interfaces through which RPAC1-containing and RPB3-containing polymerases engage regulatory proteins [39]. The differential expression of RPAC1 and RPB3 across tissues raises the possibility that the availability of exchangeable subunits may contribute to the context dependence of alternative polymerase assembly. Whether distinct RPAC1- and RPB3-containing complexes preferentially engage different transcriptional or RNA-metabolic factors remains to be determined.

### Limitations of the study

Pol II^AC^ provides an example in mammals in which regulated exchange of an evolutionarily related core subunit generates an alternative form of Pol II. However, unlike plant Pol IV and Pol V, our study does not demonstrate that Pol II^AC^ has evolved a dedicated locus-specific transcriptional function distinct from that of canonical Pol II. Whether Pol II^AC^ represents a specialized regulatory state or instead provides a transient, context-dependent form of transcriptional plasticity remains to be determined [40–43]. The physiological abundance of Pol II^AC^ under basal conditions and the extent to which RPB3-RPAC1 exchange occurs without experimental perturbation remain to be determined.

## Data availability

All sequencing datasets generated in this study have been deposited in the GEO database (GSE249073, code for reviewer: idsfaweahjulxcn). The mass spectrometry proteomics data have been deposited to the ProteomeXchange Consortium (http://proteomecentral.proteomexchange.org) via the iProX partner repository [44, 45] with the dataset identifier PXD047301. Protein structure data have been deposited in the Protein Data Bank (PDB) under the following accession codes: Pol II^WT^ (PDB ID 21QF, EMD-67913), RPB3 subunit in Pol II^WT^ (PDB ID 21TO, EMD-67989), Pol II^AC^ (PDB ID 22DJ, EMD-68184), RPAC1 subunit in Pol II^AC^ (PDB ID 21TF, EMD-67985). Western blot data have been deposited to the Mendeley Data (https://data.mendeley.com) with link https://data.mendeley.com/preview/bw84dyhcyd?a=48d8b253-a7c1-4a0e-bbe9-053e8fb704aa.

## Acknowledgments

We thank Haibo Wang for assistance with Pol II purification. This work was supported by the National Natural Science Foundation of China, the National Key R&D Program of China and the Shenzhen Medical Research Fund (grants 32350003, 32630019, 92581139, B2501005 and 2024YFA1106903), the Peking-Tsinghua Center for Life Sciences, the Beijing Advanced Center of RNA Biology (BEACON), the State Key Laboratory of Gene Function and Modulation Research, the Qidong-SLS Innovation Fund, and the Innovation Fund of Chengdu Research Institute (to X.J.). Y.P.J. was supported by a Boya Postdoctoral Fellowship from Peking University, the Start-up Research Fund of Southeast University (RF1028625151) and the Basic Research Program of Jiangsu (BK20251284). J.H. was supported in part by the China Postdoctoral Science Foundation (2017M610700).

We thank the National Center for Protein Sciences at Peking University, Beijing, China, for technical support. We thank Q.Z., H.L. and D.L. for assistance with mass spectrometry; Y.H.G. for assistance with flow-cytometry sorting; and G.L.L. for assistance with the Protein Platform for MGI2000/DNBSEQ-T7 sequencing experiments. Bioinformatic analyses were performed using the High-Performance Computing Platform of the Center for Life Sciences at Peking University.

## Author contributions

X.J. conceived and supervised the project. Y.P.J. designed and conducted most of the experiments, J.H. performed most of the bioinformatics analyses, G.P.W. performed cryo-EM data analysis under the supervision of N.G. J.L.H. and S.J.S aided in protein purification while J.L.H. assisted with truncation immunoprecipitation. Y.H.T aided in cryo-EM data collection. B.Y.L. helped with the bioinformatics analyses at the initial stage of this study. X.J. wrote the manuscript with input from Y.P.J. and J.H. All authors have read and approved the final version of the manuscript.

## STAR★METHODS

### KEY RESOURCES TABLE

| **REAGENT or RESOURCE** | **SOURCE** | **IDENTIFIER** |
|---|---|---|
| **Antibodies** |  |  |
| Anti-RPB1 | Abcam | Cat# ab817; RRID: AB_306327 |
| Anti-RPB1 | Abcam | Cat# ab26721; RRID: AB_777726 |
| Anti-RPB1 | Abcam | Cat# ab252854; RRID: AB_3753336 |
| Anti-RPC1 | Abcam | Cat# ab96328; RRID: AB_10678851 |
| Anti-GFP-tag | Abcam | Cat# ab290; RRID: AB_303395 |
| Anti-RPA1 | Santa Cruz | Cat# sc-48385; RRID: AB_675814 |
| Anti-RPAC1 | Santa Cruz | Cat# sc-374443; RRID: AB_10991310 |
| Anti-RPB7 | Santa Cruz | Cat# sc-398213; RRID: AB_2828014 |
| Anti-RPAC1 | Proteintech | Cat# 15923-1-AP; RRID: AB_2167328 |
| Anti-RPAC2 | Proteintech | Cat# 12254-1-AP; RRID: AB_10640535 |
| Anti-RPB3 | Proteintech | Cat# 13428-1-AP; RRID: AB_2167653 |
| Anti-RPB4 | Proteintech | Cat# 16093-1-AP; RRID: AB_2284144 |
| Anti-RPB5 | Proteintech | Cat# 15217-1-AP; RRID: AB_2299932 |
| Anti-RPB8 | Proteintech | Cat# 15086-1-AP; RRID: AB_2167826 |
| Anti-RPB9 | Proteintech | Cat# 17270-1-AP; RRID: AB_10836936 |
| Anti-RPB11 | Proteintech | Cat# 16403-1-AP; RRID: AB_10666162 |
| Anti-GAPDH | Proteintech | Cat# 10494-1-AP; RRID: AB_2263076 |
| Anti-Flag tag | Proteintech | Cat# 66008-4-Ig; RRID: AB_2918475 |
| Anti-His-tag | Proteintech | Cat# 66005-1-Ig; RRID: AB_11232599 |
| Anti-GFP-tag | Proteintech | Cat# 66002-1-Ig; RRID: AB_11182611 |
| Donkey Anti-Mouse IgG | Proteintech | Cat# SA00001-8; RRID: AB_2890886 |
| Donkey Anti-Rabbit IgG | Proteintech | Cat# SA00001-9; RRID: AB_2890888 |
| Anti-Myc tag | Millipore | Cat# 05-724; RRID: AB_568800 |
| Normal Rabbit IgG | Millipore | Cat# 12-370; RRID: AB_145841 |
| Normal Mouse IgG | Millipore | Cat# 12-371; RRID: AB_145840 |
| Anti-NPM1 | Bethyl | Cat# A302-402A; RRID: AB_1907285 |
| Alexa Fluor 568 Donkey anti-Mouse IgG | Thermo Fisher | Cat# A10037; RRID: AB_11180865 |
| Alexa Fluor 647 Donkey anti-Rabbit IgG | Thermo Fisher | Cat# A-31573; RRID: AB_2536183 |
| **Chemicals** |  |  |
| Protease Inhibitor Cocktail | Roche | Cat# 04693132001 |
| Ribonuclease Inhibitor | Promega | Cat# N2515 |
| FuGENE® HD Transfection | Promega | Cat# E2311 |
| Doxycycline | Sigma-Aldrich | Cat# D9891 |
| IAA (indole-3-acetic acid) | Sigma-Aldrich | Cat# I5148 |
| Puromycin dihydrochloride | Sigma-Aldrich | Cat# P8833 |
| Hygromycin B | Sigma-Aldrich | Cat# 400051 |
| Blasticidin S | Sigma-Aldrich | Cat# 203350 |
| GENETICIN | Thermo Fisher | Cat# 10131035 |
| Dynabeads™ Protein G | Thermo Fisher | Cat# 10004D |
| Dynabeads™ M-280 | Thermo Fisher | Cat# 11206D |
| Ni-NTA His-Tag Agarose | Thermo Fisher | Cat# R90115 |
| Anti-c-Myc Magnetic Beads | MCE | Cat# HY-K0206 |
| Streptavidin ST Beads 4FF | Smart-Lifesciences | Cat# SA053005 |
| Benzonase | Smart-Lifesciences | Cat# SLP00800 |
| Micrococcal nuclease | NEB | Cat# M0247 |
| DMEM | Millipore | Cat# SLM-220-M |
| Leukemia Inhibitory Factor | Millipore | Cat# ESG1107 |
| NEAA | Millipore | Cat# TMS-001-C |
| Nucleosides | Millipore | Cat# ES-008-D |
| Pen-Strep | Gibco | Cat# 15140-122 |
| L-Glutamine | Gibco | Cat# 25030-081 |
| β-ME | Gibco | Cat# ES-007-E |
| Fetal Bovine Serum (FBS) | Gibco | Cat# 10099-141 |
| Opti-Mem | Gibco | Cat# 31985070 |
| PD0325901 (Mirdametinib) | Selleck | Cat# S1036 |
| CHIR-99021 (Laduviglusib) | Selleck | Cat# S1263 |
| **Critical commercial assays** |  |  |
| DNA Library Prep Kit for Illumina | Vazyme | Cat# ND608 |
| RNA-seq Library Prep Kit | Vazyme | Cat# NR605 |
| DNA Clean & Concentrator | Magen | Cat# D2141 |
| **Deposited data** |  |  |
| Second generation sequencing data | GEO database | GSE249073 |
| Mass spectrometry proteomics | iProX | PXD047301 |
| Protein structure | Protein Data Bank (PDB) | Pol II<sup>WT</sup> (PDB ID 21QF, EMD-67913), RPB3 subunit in Pol II<sup>WT</sup> (PDB ID 21TO, EMD-67989), Pol II<sup>AC</sup> (PDB ID 22DJ, EMD-68184), RPAC1 subunit in Pol II<sup>AC</sup> (PDB ID 21TF, EMD-67985) |
| Western blot | Mendeley Data | https://data.mendeley.com/preview/bw84dyhcyd?a=48d8b253-a7c1-4a0e-bbe9-053e8fb704aa |
| **Experimental models: Cell lines** |  |  |
| Mouse: V6.5 mESC | Richard Young lab | N/A |
| Human: HEK293T | Richard Young lab | RRID: CVCL_0063 |
| **Software and algorithms** |  |  |
| GraphPad Prism 9 | GraphPad | RRID: SCR_002798 |
| ImageJ (Fiji) | NIH | N/A |
| Biacore Evaluation Software | Cytiva | N/A |
| PyMOL | Schrödinger, LLC | RRID: SCR_000305 |
| Interactive Tree Of Life (iTOL) | Letunic and Bork | RRID: SCR_018174 |
| Python v3.7.4 | N/A | https://www.python.org/ |
| Cutadapt v2.10 | Martin, 2011[46] | https://cutadapt.readthedocs.io/ |
| FastQC v0.12.1 | N/A | https://www.bioinformatics.babraham.ac.uk/projects/fastqc/ |
| Bowtie2 v2.3.5.1 | Langmead and Salzberg, 2012[47] | https://bowtie-bio.sourceforge.net/bowtie2/ |
| SAMtools v0.1.19 | Li et al., 2009[48] | https://www.htslib.org/ |
| Sambamba v0.7.0 | Tarasov et al., 2015[49] | https://github.com/biod/sambamba/ |
| deepTools v3.4.3 | Ramírez et al., 2014[50] | https://deeptools.readthedocs.io/ |
| MACS2 v2.2.5 | Zhang et al., 2008[51] | https://github.com/macs3-project/MACS/ |
| IDR v2.02 | Li et al., 2011[52] | https://github.com/nboley/idr |
| featureCounts v2.1.1 | Liao et al., 2014[53] | https://subread.sourceforge.net/ |
| DESeq2 v1.46.0 | Love et al., 2014[54] | https://bioconductor.org/packages/DESeq2/ |
| DiffBind v3.12.0 | Ross-Innes et al., 2012[55] | https://bioconductor.org/packages/DiffBind/ |
| bedtools v2.30.0 | Quinlan and Hall, 2010[56] | https://bedtools.readthedocs.io/ |
| HOMER v4.11 | Heinz et al., 2010[57] | https://homer.ucsd.edu/homer/ |
| RSeQC v4.0.0 | Wang et al., 2012[58] | https://rseqc.sourceforge.net/ |
| ggplot2 v4.0.3 | Wickham et al., 2016[59] | https://ggplot2.tidyverse.org/ |
| disgenet2r v0.99.2 | Piñero et al., 2017[60] | https://bitbucket.org/ibi_group/disgenet2r/ |
| DisGeNET v7.0 | Piñero et al., 2017[60] | https://www.disgenet.org/ |
| preprocessCore v1.74.0 | N/A | https://bioconductor.org/packages/preprocessCore/ |

### EXPERIMENTAL MODEL AND STUDY PARTICIPANT DETAILS

#### Cell lines

V6.5 mouse embryonic stem cells (mESCs) were originally isolated from the inner cell mass of embryos derived from C57BL/6 × 129/sv intercrosses and were generously provided by the Richard Young laboratory. To generate knock-in alleles, the target genomic loci were homozygously modified at their C-terminal coding regions to incorporate the desired fusion cassettes. These cells were propagated under standard mESC culture conditions at 37 °C in a humidified 5% CO₂ atmosphere, using medium composed of DMEM supplemented with 15% fetal bovine serum, leukemia inhibitory factor, non-essential amino acids, nucleosides, β-mercaptoethanol, L-glutamine, penicillin-streptomycin, and the small-molecule inhibitors PD0325901 and CHIR99021, following published protocols[61]. Mycoplasma contamination was excluded by routine testing performed at three-month intervals.

HEK293T cells, also obtained from the Young laboratory, were grown in DMEM containing 10% fetal bovine serum and 100 U/mL penicillin-streptomycin, under the same temperature and CO₂ conditions. Regular screening confirmed the absence of mycoplasma contamination in all cultures.

### METHOD DETAILS

#### Plasmid construction and gene targeting

Plasmids for degron cell line were constructed as described [62]. Briefly, gene targeting donors containing mAID-GFP tag flanked with mouse genomic sequence for targeted loci were constructed with seamless ligation kit (CU201-03, TransGen Biotech). The degron systems for RPB3 and RPAC1 are fused to the C termini of the respective endogenous loci. Plasmids for truncated RPAC1 and mutated RPAC1 rescue cell line construction were modified from pMK291-mAID-mClover-Bsr (72829, Addgene) and pMK232-CMV-OsTIR1-PURO plasmid (72834, Addgene). Briefly, truncated or mutated RPAC1 with CMV promoter and blasticidin selection marker were flanked with homologous arm from *Tigre* locus in mouse genome for stable integration were constructed with seamless ligation kit. CRISPR plasmid backbone was modified from pX330-U6-Chimeric_BB-CBh-hSpCas9 (42230, Addgene) with mCherry fluorescent protein fused with hSpCas9, and sgRNAs were cloned into it according to the instruction. For cell transfection, plasmids of donor and CRISPR sgRNA were prepared using a HiPure Plasmid EF Mini Kit (P1112-02, Magen) and were transfected into parental cell lines as needed using FuGENE HD (E2311, Promega) following the manufacturer’s protocol. After 2 days, the cells were passaged and grown for one week in the presence of selection antibiotics in the medium. For degron cell lines, the homozygous clonal lines were selected after genotyping, and these clonal cell lines were assessed for their ability to undergo IAA-induced degradation and to show expression levels similar to those in wild-type mESCs. The clones degraded with the maximum efficiency were chosen for the following assays. For rescue cell lines expressing truncated or disease-associated mutant RPAC1, clones with RPAC1 protein levels comparable to those of endogenous RPAC1 were selected. The oligonucleotide sequences used in this study are listed in Table S5.

#### Western blotting

mESCs were dissociated, collected by centrifugation at 3,500 rpm for 2 min, and resuspended in lysis buffer containing 2.5 mM MgCl₂, 0.1% NP-40, 0.25 M sucrose, 1 mM DTT, 700 mM NaCl, 25 mM HEPES (pH 7.9), and 1× protease inhibitor cocktail. Cells were lysed for 10 min on ice and centrifuged at 14,000 rpm for 10 min at 4 °C. Protein concentrations in the supernatants were determined using the Pierce BCA Protein Assay Kit (23227, Thermo Fisher Scientific). Samples were mixed with 2× Laemmli sample buffer containing 4% SDS, 20% glycerol, 0.2 M DTT, and 0.2% bromophenol blue and heated at 100 °C for 10 min. Samples were separated by 8–12% SDS-PAGE and transferred onto PVDF membranes at 300 mA for 2 h. Membranes were blocked with 5% skim milk in PBST for 1 h at room temperature and incubated overnight at 4 °C with primary antibodies diluted in 5% BSA in PBST according to the manufacturers’ recommendations. The following day, membranes were washed three times for 5 min each with PBS containing 0.1% Tween-20 at room temperature and incubated with secondary antibodies diluted 1:10,000 in 5% BSA in PBS containing 0.1% Tween-20 for 1 h at room temperature. Membranes were subsequently washed three times and imaged using a GE AI600 RGB imaging system. Images were analyzed and panels were assembled using ImageJ while preserving signal linearity.

#### Protein purification

The pET28a constructs encoding RPAC1-GFP, RPB3-GFP, RPB11-GFP, or GFP, each containing an HRV 3C protease cleavage site, were individually transformed into chemically competent Transetta (DE3) E. coli cells. RPAC1-GFP carried an N-terminal 6×His-SUMO tag and a C-terminal 6×His tag, whereas all other constructs carried only an N-terminal 6×His-SUMO tag. Recombinant proteins were produced in the presence of 200 nM IPTG for 18 h at 16°C, and cells were lysed by sonication (12 min duration, 2 s on/4 s off, 45% amplitude). DNA or RNA was digested with 1 μg/ml benzonase (SLP00800, Smart-Lifesciences) for 30 min on ice. The 6×His-tagged recombinant proteins were purified using Ni-NTA agarose according to the manufacturer’s instructions. For RPB11-GFP, the purified protein was incubated with HRV 3C protease overnight at 4°C to remove the N-terminal 6×His-SUMO tag, followed by incubation with GST beads to remove the GST-tagged HRV 3C protease, yielding tag-free RPB11-GFP. The eluates were collected, concentrated, and further purified by size-exclusion chromatography using a Superdex 75 FPLC gel-filtration column. Appropriate fractions were collected and concentrated.

#### In vitro pulldown

For pulldown assays performed in vitro, antibody-conjugated beads were incubated with 10 μg of recombinant protein in 100 μl binding buffer (20 mM Tris-HCl, pH 7.5, 150 mM NaCl) for 2 h at 4 °C with rotation. Following a wash step, putative interacting proteins were introduced and allowed to bind under identical conditions for another 2 h. The beads were subsequently washed five times using a higher-stringency buffer (20 mM Tris-HCl, pH 7.5, 300 mM NaCl), after which they were resuspended in protein loading buffer and boiled at 100 °C for 10 min. Samples were then analyzed via Western blot. For SDS-PAGE analysis of RPAC1-RPB11 pull-down assays, 2.5 μM recombinant GFP-His or RPAC1-His (200 μl) was incubated with Ni-NTA beads for 1 h at 4 °C with rotation to immobilize the His-tagged bait proteins. The beads were washed three times with SPR buffer (10 mM HEPES, pH 7.5, 150 mM NaCl, and 0.05% Tween-20) to remove unbound proteins. Subsequently, 2 μM His-SUMO-tag-removed RPB11-GFP proteins were added and incubated with the beads for 1 h at 4 °C with rotation. Following incubation, the beads were washed five times with SPR buffer supplemented with 20 mM imidazole. The bound proteins were eluted by boiling the beads in protein loading buffer at 100 °C for 15 min and analyzed by SDS-PAGE followed by Coomassie Brilliant Blue staining.

#### Surface plasmon resonance analysis

Surface plasmon resonance (SPR) experiments were performed using a Biacore system equipped with CM5 sensor chips. Proteins were immobilized onto CM5 sensor chips by amine coupling according to the manufacturer’s instructions. The running buffer used for all SPR measurements was SPR buffer (10 mM HEPES, pH 7.5, 150 mM NaCl, and 0.05% Tween-20). For analysis of the RPAC1-RPB11 interaction, purified RPAC1-GFP and GFP control proteins were immobilized on separate CM5 sensor chips, and increasing concentrations of RPB11 were injected over the immobilized surfaces. Association and dissociation phases were monitored for 180 s and 300 s, respectively. After each cycle, the sensor surface was regenerated using 10 mM glycine-HCl (pH 2.0). Sensorgrams were double-referenced by subtraction of the response from the blank reference channel. The equilibrium dissociation constants (KD) were determined by fitting the sensorgrams using a 1:1 binding model.

#### Native chromatin fraction isolation for co-immunoprecipitation

mESCs were dissociated, collected by centrifugation at 3,500 rpm for 2 min, and washed once with PBS containing 1 mM EDTA. Cells were resuspended in CE buffer (10 mM HEPES, pH 7.6, 60 mM KCl, 1 mM EDTA, 0.1% NP-40, 1 mM DTT, and 0.34 M sucrose) and incubated on ice for 5 min. The samples were then centrifuged at 3,500g for 15 min at 4 °C. The supernatant (cytoplasmic fraction) was discarded, and the pellets were washed once with PBS containing 1 mM EDTA. The pellets were resuspended in glycerol buffer (20 mM Tris·HCl, pH 8.0, 75 mM NaCl, 0.5 mM EDTA, 0.85 mM DTT, and 50% (vol/vol) glycerol) and mixed with an equal volume of nuclei lysis buffer (10 mM HEPES, pH 7.6, 1 mM DTT, 7.5 mM MgCl₂, 0.2 mM EDTA, 0.3 M NaCl, 1 M urea, and 1% NP-40). The samples were mixed thoroughly, incubated on ice for 2 min, and centrifuged at 12,000 rpm for 2 min at 4 °C. The supernatant (nucleoplasmic fraction) was discarded, and the pellets (chromatin fraction) were washed twice with 1 ml PBS containing 1 mM EDTA. The chromatin pellets were resuspended in CSKII buffer (10 mM PIPES, pH 6.8, 50 mM NaCl, 0.3 M sucrose, 6 mM MgCl₂, and 1 mM DTT) supplemented with 5 μl micrococcal nuclease (M0247, NEB), 5 μl DNase I (M0303, NEB), and 5 μl RNase A (2158, Takara). Samples were incubated with rotation at 700 rpm for 30 min at 37 °C. An equal volume of CSKII buffer containing 0.5 M (NH_4_)_2_SO_4_ was then added, and samples were incubated for 10 min at room temperature. Samples were centrifuged at 1,200g for 6 min, and the supernatants were collected. For immunoprecipitation, samples were incubated with the indicated antibodies and protein G-coupled beads for 12 h at 4 °C. The beads were washed four times with wash buffer (30 mM HEPES, pH 7.6, 0.1 M NaCl, 0.5% NP-40, and protease inhibitor cocktail) and boiled at 100 °C for 10 min. The supernatants were collected and analyzed by western blotting.

#### Cryo-EM sample preparation and data acquisition

For purification of the Pol II complex, the endogenous C-terminus of RPB1 was fused with a Twin-Strep-tag in RPB3 degron mESCs. More than two hundred 15-cm plates of mESCs at 80% confluence were collected for each cryo-EM sample preparation. Briefly, RPB3 degron mESCs were treated with IAA for 3 h to enrich Pol II^AC^ for structural analysis, then scraped and centrifuged at 3500 rpm for 2 min. The pellet was washed once with PBS/1 mM EDTA. Native chromatin fraction was isolated as described previously for RPB1 immunoprecipitation using Streptactin beads (SA053005, Smart-Lifesciences) [30, 63], as described in “Native chromatin fraction isolation for co-immunoprecipitation” in “METHODS” section. After 4 h of incubation, the Streptactin beads were washed four times with buffer A (10 mM PIPES pH 6.8, 50 mM NaCl, 0.3 M sucrose, 6 mM MgCl_2_, 0.25 M (NH_4_)2SO_4_, 1 mM DTT), three times with buffer B (10 mM PIPES pH 6.8, 50 mM NaCl, 0.3 M sucrose, 6 mM MgCl_2_, 1 mM DTT), and twice with buffer C (50 mM HEPES pH 7.8, 150 mM NaCl, 10 μM ZnCl_2_). The Pol II complex was eluted four times with 5-column volumes of elution buffer (20 mM biotin, 50 mM HEPES pH 7.8, 150 mM NaCl, 10 μM ZnCl_2_), each elution performed for 10 min at 4°C with rotation. The eluted sample was concentrated using a 30 kDa spin concentrator (88502, Thermo Fisher) to approximately 1 mg/ml for cryo-EM sample preparation.

Holey carbon grids (Quantifoil Au R1.2/1.3, 300 mesh) were treated with Solarus 950 plasma cleaner (Gatan) with Ar/O2 for 20 seconds for Glow-discharge before cryo-EM sample preparation. 4 μL aliquots of freshly prepared Pol II complex were applied on the Glow-discharged grids, blotted with filter paper (Whatman No. 1) with force set to −2 for 1.5 s at 4°C and 100% humidity, and plunge-frozen in liquid ethane using a Vitrobot Mark IV (Thermo Fisher). The cryo-grids were screened on a 200 kV Talos Arctica microscope equipped with a FEI Ceta camera and a K2 Summit direct electron detector (Gatan). Data collection was carried out with Titan Krios electron microscope (Thermo Fisher) operated at 300 kV. Images were recorded with a K3 Summit direct electron detector (Gatan) in the super-resolution mode at a nominal magnification of 81,000x with a calibrated pixel size of 1.07 Å and a dose rate of 17.9 e−/pixel/s. Movies were recorded automatically using the EPU software. A GIF Quantum energy filter (Gatan) with a slit width of 20 eV was used in front of the detector. The defocus range was set from 1.0 to 1.4 μm. The total exposure time was 3.84 s. 32 frames per image were acquired. Directional FSC analyses were performed using the 3DFSC program with independently reconstructed half-maps for the whole and local reconstructions of Pol II with RPAC1 and Pol II with RPB3. Global resolutions were estimated using the FSC = 0.143 criterion [64]. Map-to-model FSC curves between the atomic model and the final map are shown in black, with resolutions at FSC = 0.5 indicated. Statistics for data collection are summarized in Supplementary Table 3.

#### Image processing and model building and refinement

To determine the 3D structure of the canonical Pol II and alternative Pol II^AC^, three batches of a total of 14,982 movie stacks were recorded. Raw movie frames were aligned and averaged to generate Patch Motion Corrected summed images with a pixel size of 1.07 Å using CryoSPARC. Patch CTF Estimation was subsequently employed to calculate the contrast transfer function (CTF) parameters for each motion-corrected image. All subsequent data processing steps were conducted entirely within the CryoSPARC platform. Particles were initially selected via Blob picking, followed by 2D classification to generate templates for automated particle picking. Using these templates, a total of 8,001,132 particles were automatically picked from the motion-corrected micrographs. The picked particles were then subjected to three successive rounds of ab initio reconstruction and heterogeneous refinement. A subset of 1,478,437 particles was selected for two subsequent rounds of 2D classification, from which 1,166,473 particles were further sorted for the 3D structure determination of canonical Pol II and alternative Pol II^AC^. Using these 1,166,473 particles, CryoSPARC 3D classification with a focused mask covering the RPB3/RPAC1 regions was performed. From the classification outputs, one class comprising 243,443 particles—whose density best matched the AlphaFold-predicted [65] RPAC1 structure—was selected for further 3D structure determination of Pol II^AC^. In contrast, the remaining six classes, totaling 923,030 particles, were used to resolve the structure of canonical Pol II. According to the gold-standard FSC 0.143 criterion, the canonical Pol II density map achieved an overall resolution of 2.9 Å, while the Pol II^AC^ density map reached an overall resolution of 3.0 Å. Subsequent local refinement further produced RPB2-centered and RPAC1-centered density maps at resolutions of 2.9 Å and 3.0 Å, respectively. The maps were analyzed using UCSF Chimera [66] or ChimeraX. Workflow of the data processing was illustrated in Figure S2. EMReady [67] was employed to post-sharpen the EM maps to facilitate model building. Most of the canonical Pol II and Pol II^AC^ models were modified from a previously reported structure (PDB:5flm) using Coot [68], and partial region of the model was predicted from AlphaFold2. The structure was further refined in Real-space in PHENIX [69]. Since the Pol II complexes were purified from cells, the resulting particles represent an average across diverse genomic loci. Because the complexes were purified from endogenous genomic loci, the associated nucleic-acid sequences were heterogeneous. Accordingly, only sequence-independent or well-resolved features of the DNA/RNA density were modeled.

#### Immunofluorescence staining

mESCs were passaged on glass-coverslips, fixed with 4% paraformaldehyde in 1×PBS for 10 min at room temperature. 0.1% Triton-X100 was used for cell permeabilization following blocking with 5% BSA diluted in 1×PBS for 1 h at 4 °C. Primary antibody (RPAC1, sc-374443 Santa Cruz; NPM1, A302-402A Bethyl) incubation was conducted in 4% BSA overnight at 4 °C, followed by three times wash in 1×PBS for 5 min. Primary antibodies were recognized by fluorescent secondary antibody in the dark for 1 h, three times washed in 1×PBS for 5 min, 1 μg/ml DAPI (D3571, Thermo Fisher) staining for 10 min at RT in the dark. Glass slides were mounted onto slides with VECTASHIELD® Antifade Mounting Medium (H-1000, Vector Lab). Coverslips were sealed with transparent nail polish and stored at 4 °C in the dark. Images were acquired at the Nikon A1RSi+ confocal microscope with 100× oil objective using NIS-Elements software and a Hamamatsu ORCA-ER CCD camera (Fenghuang Microscopy Facility, PKU), image stacks with 0.12 μm intervals were acquired and computationally reconstructed to generate super-resolution optical serial sections, and then post-processed using Volocity, software available at https://www.winsite.com/authors/perkinelmer/1/.

#### ChIP-seq/qPCR, ChIP-mass spectrometry

The ChIP procedure was modified from a previously published protocol [70]. Briefly, cells (with 5% amount of 293T or Drosophila S2 cells as spike-in) were fixed with 1% formaldehyde for 10 min at room temperature, after which chromatin fractions were isolated. Micrococcal nuclease (40 U; M0247, NEB) was added to the chromatin fraction and incubated at 37 °C for 15 min. MNase was then inactivated by adding 20 μl of 0.5 M EDTA and 40 μl of 0.5 M EGTA. The resulting pellets were resuspended in 1 ml of sonication buffer and sonicated using a Bioruptor with the following settings: high energy, 30 s on/60 s off, 20 cycles. Samples were then centrifuged twice at 12,000 rpm for 10 min at 4 °C. Subsequent antibody enrichment and ChIP DNA/protein collection were performed as previously described. For ChIP-seq library preparation, the entire ChIP DNA sample or 20 ng of input DNA was used to construct Illumina sequencing libraries using the VAHTS Universal Pro DNA Library Prep Kit for Illumina (ND608, Vazyme), according to the manufacturer’s instructions. PCR-amplified libraries were size-selected by gel extraction to obtain DNA fragments of 200–500 bp and eluted in 30 μl of water. Library quality and concentration were assessed using a Bioanalyzer and Qubit assay, respectively. Libraries were sequenced on an Illumina HiSeq X Ten platform using 150-bp paired-end sequencing. For ChIP-qPCR, DNA was analyzed using ChamQ Universal SYBR qPCR Master Mix (Q711-02, Vazyme) with the indicated primers. For ChIP-western blotting, samples were processed as described in the western blotting section. For ChIP-mass spectrometry (ChIP-MS), samples were analyzed using a high-resolution mass spectrometer (Orbitrap Fusion Lumos, Thermo Fisher Scientific) according to the manufacturer’s instructions. Detailed mass spectrometry analysis procedures are provided in the Supplementary Information.

#### Transient transcriptome sequencing (TT-seq)

TT-seq was performed with modifications to previously published protocols [71, 72]. Briefly, cells were pretreated as indicated and metabolically labeled with 1 mM 4-thiouridine (4sU; T820213, Macklin) for 30 min. In parallel, 10% as many Drosophila S2 cells, subjected to the same 4sU-labeling treatment, were added as spike-in controls. Total RNA was extracted using TRIzol reagent according to the manufacturer’s instructions. A total of 500 μg RNA was fragmented by sonication using a Diagenode Bioruptor Plus at high energy for 10 cycles of 30 s on/30 s off. The fragmented RNA was divided equally into two tubes and biotinylated in 1 ml of biotinylation master mix containing 10 mM Tris-HCl (pH 7.4), 1 mM EDTA and 200 μg ml⁻¹ Biotin-HPDP (B871617, Macklin) for 2 h with rotation in the dark. Biotinylated RNA was extracted with phenol/chloroform/isoamyl alcohol (25:24:1) and enriched using Dynabeads M-280 (11206D, Thermo Fisher Scientific) according to the manufacturer’s instructions. Following a second extraction with TRIzol reagent, purified RNA was used for library preparation with the VAHTS Universal V8 RNA-seq Library Prep Kit (NR605, Vazyme) according to the manufacturer’s instructions. Libraries were sequenced on an Illumina NovaSeq platform using 150-bp paired-end sequencing by Annoroad Gene Technology (Beijing) Co., Ltd.

### QUANTIFICATION AND STATISTICAL ANALYSIS

#### Chromatin binding sequencing analysis

ChIP-seq sequencing reads were processed according to our previously published study [62]. Adapter sequences and low-quality bases were removed using Cutadapt, and read quality was assessed using FastQC [46]. The resulting qualified reads were aligned to the mm10 mouse genome using Bowtie2 (v2.3.5.1) [47] with the following options: -p 10 --local --very-sensitive-local. PCR duplicates and reads with low mapping quality (MAPQ < 20) were filtered out using sambamba (v0.7.0) and SAMtools (v0.1.19) [48, 49]. Trimmed reads were individually aligned to the mm10 and hg19 reference genomes using Bowtie2 for samples containing spike-in controls. Subsequently, uniquely mapped reads were calibrated to the human spike-in and converted into bigwig files representing the normalized read density in terms of reads per genome coverage (RPGC) by employing an in-house script and using the bamCoverage module of deepTools suite (v3.4.3) with the parameters “--normalizeUsingRPGC --bs 10”. Technical replicate bigwig files were merged for visualization purposes. Peak calling was done using MACS2 (v2.2.5) [51] with the options “-f BAMPE -B --shift 100 --SPMR --nomodel --extsize 200 --mfold 10 50 --keep-dup 1 -q 0.0005” for each replicate. Highly reproducible peaks were determined based on an irreproducible discovery rate (IDR) cutoff of 0.05, while peaks overlapping with the ENCODE blacklisted regions were excluded using bedtools (v2.30.0) [56]. Differential analysis was carried out using DiffBind (v3.12.0) [55], with the spike-in reads serving as size factors. Regions with a false discovery rate (FDR) < 0.05 were considered significantly changed. Metagene and heatmap plots were generated using the plotHeatmap module of deepTools. To remove unwanted technical variation, quantile normalization was performed on subsets of samples. The untreated samples were divided into 50-bp bins, and the quantile normalization method was applied using the R package. The treated samples were then rescaled based on the fold change observed in each bin between the untreated and quantile-normalized samples. Peaks across various genomic regions were annotated using the Homer annotatePeaks.pl script (v4.11) [57]. The resulting annotations were then visualized as a donut pie chart using ggplot2. mRNA and lncRNA were classified based on mouse GENCODE annotations (GRCm38/M23) downloaded from the gencodegenes.org website. Transcriptional start site (TSS) regions were defined as ±2 kb from the annotated start sites, while transcriptional termination site regions were defined as ±2 kb from the annotated end sites, excluding any overlap with TSS regions. Enhancers in mESCs were defined as H3K27ac peaks that did not overlap with a promoter. tRNA loci were derived from the UCSC Table Browser.

#### TT-seq mapping and analysis

TT-seq processing followed a previously published approach [61]. Briefly, ribosomal reads were eliminated by aligning them to a single copy of the mouse rDNA sequence. Adapter trimming and quality control were performed separately using cutadapt and RseQC (v4.0.0) [58]. Clean reads were then aligned to a concatenated genome comprising the mouse mm10 and fly dm6 assemblies using bowtie2 with default settings. Reads that mapped non-uniquely or were not properly paired were discarded, and PCR duplicates were removed using Sambamba. Uniquely mapped reads were split and separately counted for the mouse and *Drosophila* chromosomes using SAMtools. The consequent BAM files derived from the mouse genome were converted to bigwig files, separated by strand, and calibrated to *Drosophila* spike-in controls using bamCoverage from deeptools. Subsequently, bigWig tracks were generated for visualization by merging data from different biological replicates within the same treatment and calculating the averaged signal using the mean operator from the WiggleTools (v1.2) package [73]. Reads mapped to gene body regions (+300 bp to TES) of each gene were counted in a strand-specific fashion using featureCounts, then internally calibrated using spike-in to quantitatively compare gene expression across different conditions.

#### Metagene profiles, heatmaps, and volcano plots

For heatmaps centered on tRNA genes or ChIP-seq peaks, matrices were generated using deepTools computeMatrix with the reference-point mode and options -a 3000 -b 3000. The resulting matrices were visualized using plotHeatmap, showing regions from 3 kb upstream to 3 kb downstream of tRNA genes or peaks. Regions were ranked by descending RPAC1 ChIP-seq read density. tRNA genomic coordinates were obtained from the UCSC Table Browser in BED format.

For metagene profiles centered on transcription start sites (TSSs), matrices were generated using computeMatrix in reference-point mode with options -b 2000 -a 2000, covering a region from 2 kb upstream to 2 kb downstream of the TSS. Metagene profiles were visualized using plotProfile. For analyses centered on tRNA genes, profiles were generated within a ±1 kb window around the tRNA genes, with the flanking region extended to ±3 kb to visualize Pol III ChIP-seq signal across and around tRNA genes. Metagene profiles of Pol II ChIP-seq signal across active mRNA genes were generated using computeMatrix and plotProfile in deepTools. The list of active genes (N = 8,845) was obtained from our previous study based on background estimation from PRO-seq data [24, 25].

TT-seq metagene profiles were generated using a custom script. Each gene was divided into 1,100 equally sized bins, with the gene body represented by 5 kb and 3 kb flanking regions on either side, using 10-bp bins. Read pairs were assigned as sense or antisense according to their orientation relative to the gene strand.

Differential analysis of ChIP-seq binding intensity at specified peak regions was performed using a false discovery rate (FDR) < 0.05 and an absolute fold change (|FC|) > 2 as significance thresholds. MA plots were generated using the plotMA function in DiffBind, with spike-in reads used as size factors.

Read counts from ChIP-seq or TT-seq data at tRNA regions or mRNA promoters were obtained in a strand-specific manner using featureCounts. The resulting count matrices were analyzed using DESeq2 to identify differentially occupied or transcribed tRNA or mRNA gene sets following depletion of individual factors. Volcano plots for ChIP-seq or TT-seq data were generated based on fold changes and *P* values from the DESeq2 Wald test. Read counts were normalized using spike-in controls and log2-transformed for visualization.

#### ChIP-MS data analysis

ChIP-MS analysis was performed following the previously described protocols [70, 74]. Peptides were mapped using Proteome Discoverer software, and protein quantification was achieved by aggregating the abundances of uniquely allocated peptides. These quantified proteins were then subjected to differential analysis. In cases where proteins had missing values in any sample, imputation was carried out by randomly sampling from a Gaussian distribution centered around a minimal value. This procedure utilized the MinProb function implemented in the R package DEP (v1.24.0). Normalized abundances were analyzed using DEP, which incorporates limma as the method for differential enrichment analysis. Proteins exhibiting a p-value < 0.05 and a fold change > 1.5 (ChIP vs. Input) were considered significantly altered. GO analysis was done for the proteins enriched using the DAVID Knowledgebase (v2023q2) with default settings to identify enriched terms. The GO term categories considered were GOTERM_BP (Biological Process), GOTERM_MF (Molecular Function), GOTERM_CC (Cellular Component), and KEGG_PATHWAY.

#### Re-analysis of published bulk and single-cell RNA-seq datasets

Publicly available bulk and single-cell RNA-seq data from various studies were compiled for analysis. The primary single-cell dataset utilized here is the Mouse Cell Atlas (MCA) [75], which encompasses the sequencing of more than 50 tissues to discern the genetic signatures throughout the lifespan of a mouse, of which 43 passed the author’s quality control measures. We downloaded an expression matrix (’MCA_Figure2-batch-removed.txt.tar.gz’) and the cell metadata (’MCA_Figure2_Cell.info.xlsx’) from Figshare (https://figshare.com/articles/MCA_DGE_Data/5435866), which contains high-quality data from approximately 60,000 cells, including around 1,500 cells from the 43 tissues. Cell population identities were determined through the original clustering analysis performed by the authors. Tissue cell identities were extracted from the ‘Tissue’ annotations. Gene expression was filtered for the 18 unique adult tissues and subsequently scaled to 1 million reads for each cell type/tissue. The expression values were then log-normalized. To assess gene expression specificity, we calculated a metric by dividing the mean expression of each gene in each cell type by the mean expression of that gene across all cell types. This gene specificity score represents the proportion of total gene expression observed in a particular cell type relative to the overall expression across all cell types.

Bulk-tissue RNA-seq gene expression data for 53 tissues were obtained from the Genotype-Tissue Expression (GTEx) Consortium (v8), comprising 17,382 RNA-seq samples. Precomputed median expression values across individuals were used to calculate the relative expression of each target RNA polymerase (RNAP) subunit across the filtered tissues. Tissues with fewer than 20 individuals were excluded. Among the remaining tissues, the four tissues with the highest relative expression levels were selected for presentation. Human gene names were then converted to their corresponding mouse homologues.

We next examined the relative expression of RPAC1/RPB3, together with representative subunit ratios as controls, in four cancer cell lines representing prostate, skin, thyroid and esophageal cancers. These cell lines were selected based on the highest RPAC1/RPB3 expression ratios identified in the GTEx analysis. Gene expression profiles for these cell lines were obtained from the DepMap data collection (DepMap Public 22Q2).

To assess the disease relevance of RPAC1, we utilized the disgenet2r package (v0.99.2) to query the DisGeNET database [60]. The gene2disease function allowed us to retrieve MeSH Disease Classes associated with RPAC1 and determine the percentage of diseases within each MeSH disease class. We considered diseases associated with RPAC1 that received a confidence score > 0.2 across all data sources. Transcriptomic and epigenomic datasets, along with gene feature information, were obtained and analyzed as described in our previously published work [25].

#### Phylogenetic analysis of RNAP subunits

Protein sequences of bacterial RNAP subunit α, archaeal Rpo3, and eukaryotic RPB3 and RPAC1 were retrieved from UniProt and NCBI. Protein sequences were aligned with MAFFT v7 (--auto). Poorly aligned regions were trimmed using trimAl v1.5 (automated1). Maximum-likelihood phylogenetic inference was performed using IQ-TREE v2.4.0 with ModelFinder selecting the best-fit substitution model, and node support assessed by 1000 ultrafast bootstrap replicates. Trees were visualized and annotated in iTOL v7. The tree was rooted using *E. coli* RNAP α as an outgroup.

#### Statistical analysis

Sequencing experiments were performed using two biological replicates unless otherwise indicated in the figure legends. Statistical significance between groups was assessed using two-tailed Student’s t-tests or the two-sided Wilcoxon rank-sum test, as appropriate. P-values, statistical tests and the corresponding numbers of observations are indicated in the figure panels or legends. Data processing and analysis, including statistical testing, clustering and plotting, were performed using Python (v3.7.4; www.python.org), R (v4.3.1; www.r-project.org) and Microsoft Excel. Custom code used in this study is available upon request.

