## supplementary figure for "Regulated Subunit Exchange Generates an Alternative RNA Polymerase II Assembly"

Figure S1

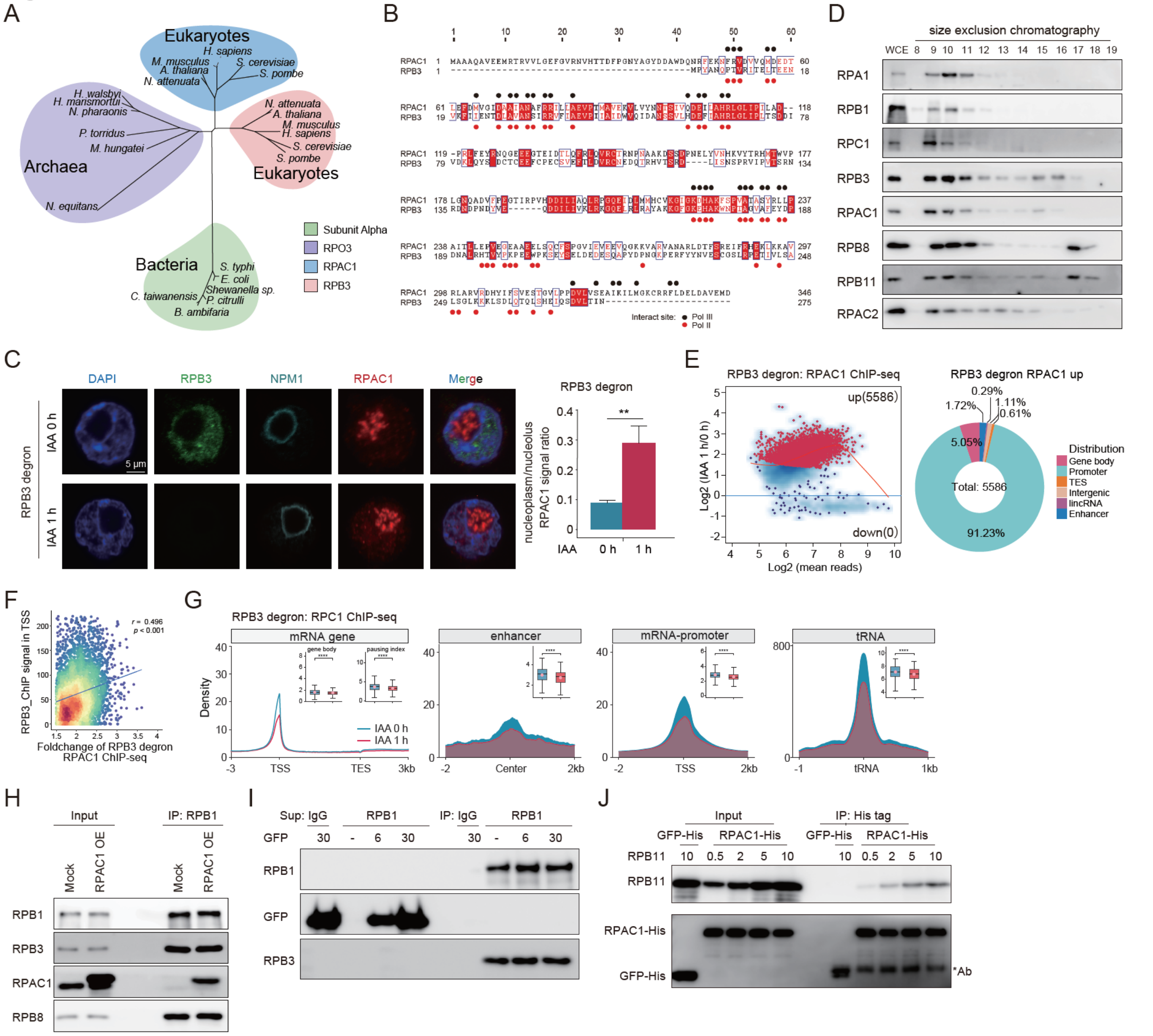


**Figure S1. Sequence and biochemical analyses support RPAC1 incorporation into Pol II.**

A. Maximum-likelihood phylogenetic tree of bacterial RNAP α, archaeal Rpo3, and eukaryotic RPB3 and RPAC1 sequences, rooted with E. coli α, illustrating their evolutionary relationships.

B. Multiple sequence alignment of mouse RPAC1 and RPB3 generated using ClustalW and visualized with ESPript 3.0. Conserved residues are highlighted in red. Known RNA polymerase interaction sites obtained from the InterPro database are indicated by black or red spheres.

C. Representative immunofluorescence images of RPAC1 and NPM1, together with DAPI and GFP signals, in RPB3 degron mESCs before and after 1 h of IAA treatment. NPM1 marks the nucleolus. Quantification shows an increased nucleoplasmic-to-nucleolar RPAC1 signal ratio following acute RPB3 depletion. Scale bar, 5 μm. More than 10 samples were quantified. Statistical significance was assessed using two-tailed Student's t-test (**$P < 0.01$).

D. Size-exclusion chromatography of mESC chromatin extracts. Aliquots of the indicated fractions were analysed by immunoblotting for the indicated RNA polymerase subunits. WCE, whole-cell extract.

E. Left, MA plot showing differential RPAC1 ChIP-seq signal around RPB3-RPAC1 peaks in RPB3 degron mESCs before and after 1 h of IAA treatment. Regions with significantly increased or decreased RPAC1 occupancy were identified using DiffBind (FDR < 0.05 and $|\log_2 FC| > 1$) and highlighted in red. Right, Genomic distribution of regions with increased RPAC1 occupancy (N = 5,586) following RPB3 depletion.

F. Scatter plots showing the correlation between changes in RPAC1 ChIP-seq signal following RPB3 depletion and RPB3 occupancy at transcription start sites (TSSs). Pearson correlation coefficients (ρ) and P values are indicated.

G. Genome-wide RPC1 ChIP-seq analysis following RPB3 depletion. Spike-in-normalized RPC1 metagene profiles are shown across mRNA gene bodies, enhancers, mRNA promoters and tRNA loci in control (IAA, 0 h) and RPB3-depleted (IAA, 1 h) cells. Insets show quantification of the mean ChIP-seq signal for each genomic feature. For active mRNA genes, gene-body occupancy and the pausing index (PI) were additionally quantified. PI was calculated as the ratio of promoter-proximal signal (TSS −30 to +300 bp) to normalized gene-body signal (TSS +300 bp to TES). Statistical significance was assessed using two-sided Wilcoxon rank-sum test (****P < 0.0001).

H. 293T cells were transfected with a CMV-driven RPAC1-Flag expression plasmid (RPAC1 OE) or empty vector (Mock) for 24 h. Native chromatin fractions were subjected to anti-RPB1 immunoprecipitation and analysed by immunoblotting.

I. Native chromatin fractions from mESCs were immunoprecipitated with IgG or anti-RPB1. RPB1 immunoprecipitates were incubated with 0, 6 or 30 µM purified GFP for 4 h, and IgG immunoprecipitates were incubated with 30 µM GFP for 4 h. Supernatant (Sup) and immunoprecipitate (IP) fractions were analysed by immunoblotting.

J. *In vitro* pull-down assay using purified His-tagged RPAC1 or GFP and increasing concentrations of purified GFP-tagged RPB11. Bound proteins were analysed by SDS-PAGE and immunoblotting. Asterisk indicates the antibody heavy chain.

Figure S2

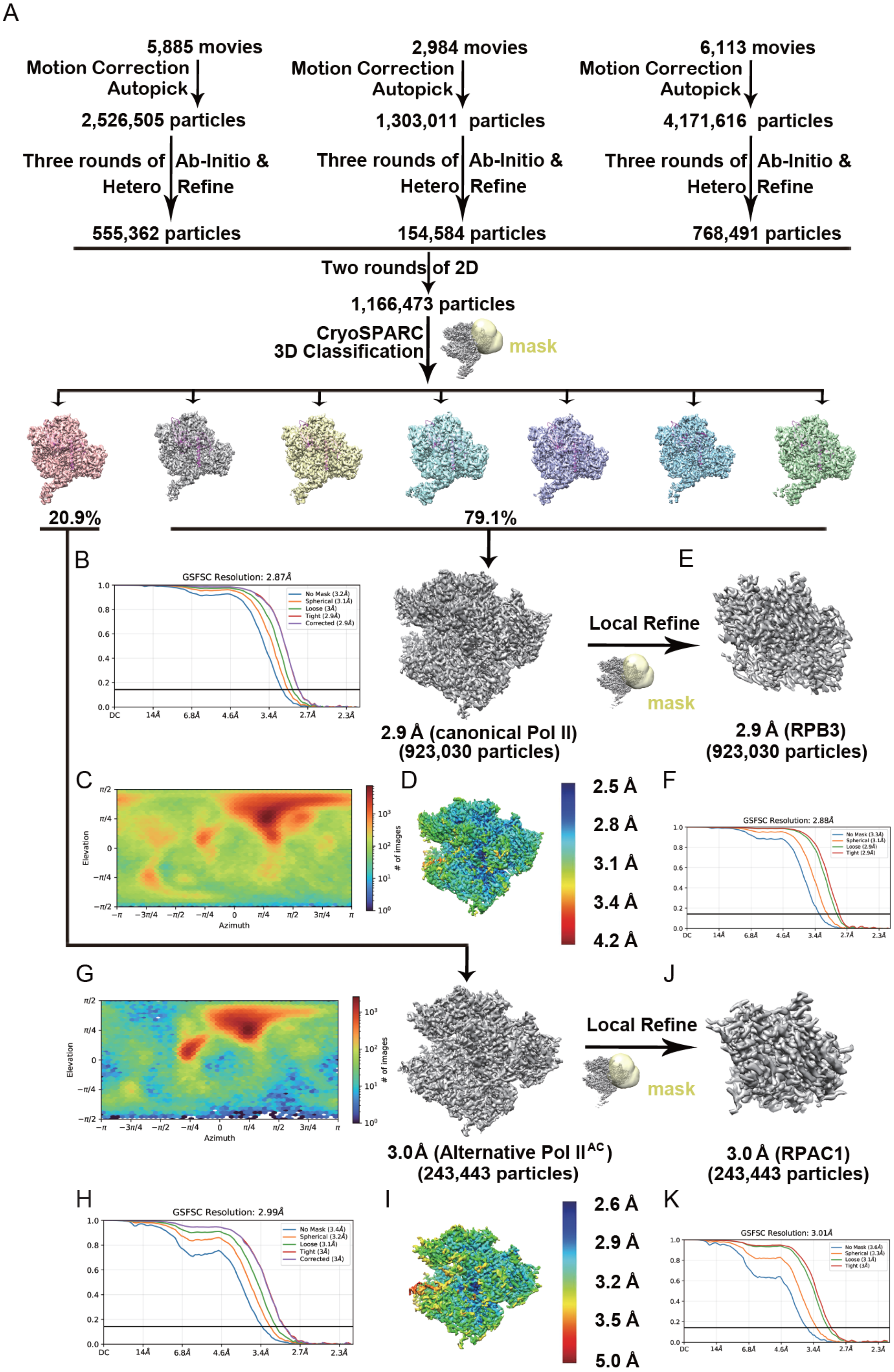

A
5,885 movies
Motion Correction
Autopick
2,526,505 particles
Three rounds of Ab-Initio &
Hetero Refine
555,362 particles
2,984 movies
Motion Correction
Autopick
1,303,011 particles
Three rounds of Ab-Initio &
Hetero Refine
154,584 particles
6,113 movies
Motion Correction
Autopick
4,171,616 particles
Three rounds of Ab-Initio &
Hetero Refine
768,491 particles
Two rounds of 2D
1,166,473 particles
CryoSPARC
3D Classification
mask
20.9%
79.1%
B
GSFSC Resolution: 2.87Å
No Mask (3.2Å)
Spherical (3.1Å)
Loose (3Å)
Tight (2.9Å)
Corrected (2.9Å)
1.0 0.8 0.6 0.4 0.2 0.0
DC 14Å 6.8Å 4.6Å 3.4Å 2.7Å 2.3Å
2.9 Å (canonical Pol II)
(923,030 particles)
Local Refine
mask
E
2.9 Å (RPB3)
(923,030 particles)
C
Elevation
π/2 π/4 0 −π/4 −π/2
Azimuth
−π −3π/4 −π/2 −π/4 0 π/4 π/2 3π/4 π
# of images
$10^3$ $10^2$ $10^1$ $10^0$
D
2.5 Å
2.8 Å
3.1 Å
3.4 Å
4.2 Å
F
GSFSC Resolution: 2.88Å
No Mask (3.3Å)
Spherical (3.1Å)
Loose (2.9Å)
Tight (2.9Å)
1.0 0.8 0.6 0.4 0.2 0.0
DC 14Å 6.8Å 4.6Å 3.4Å 2.7Å 2.3Å
G
Elevation
π/2 π/4 0 −π/4 −π/2
Azimuth
−π −3π/4 −π/2 −π/4 0 π/4 π/2 3π/4 π
# of images
$10^3$ $10^2$ $10^1$ $10^0$
3.0 Å (Alternative Pol $II^{AC}$)
(243,443 particles)
Local Refine
mask
J
3.0 Å (RPAC1)
(243,443 particles)
H
GSFSC Resolution: 2.99Å
No Mask (3.4Å)
Spherical (3.2Å)
Loose (3.1Å)
Tight (3Å)
Corrected (3Å)
1.0 0.8 0.6 0.4 0.2 0.0
DC 14Å 6.8Å 4.6Å 3.4Å 2.7Å 2.3Å
I
2.6 Å
2.9 Å
3.2 Å
3.5 Å
5.0 Å
K
GSFSC Resolution: 3.01Å
No Mask (3.6Å)
Spherical (3.3Å)
Loose (3.1Å)
Tight (3Å)
1.0 0.8 0.6 0.4 0.2 0.0
DC 14Å 6.8Å 4.6Å 3.4Å 2.7Å 2.3Å

**Figure S2. Cryo-EM data-processing and classification strategy for canonical Pol II and alternative Pol $II^{AC}$.**

A. Cryo-EM data-processing workflow for reconstruction of canonical Pol II and alternative Pol $II^{AC}$. The purple structural model fitted into the 3D classification maps generated by CryoSPARC corresponds to RPAC1. Particles that aligned with the RPAC1 density were classified as alternative Pol $II^{AC}$ (20.9%), whereas the remaining six classes lacking RPAC1 density were classified as canonical Pol II (79.1%).

B. Gold-standard Fourier shell correlation (FSC) curve for the final canonical Pol II map, with the resolution estimated at the 0.143 FSC criterion.

C. Euler-angle distribution of particles contributing to the final canonical Pol II reconstruction.

D. Local-resolution estimation of the final canonical Pol II map calculated using CryoSPARC.

E. Three-dimensional reconstruction of the local map encompassing the RPB3 subunit in canonical Pol II.

F. Gold-standard FSC curve for the local RPB3 map, with the resolution estimated at the 0.143 FSC criterion.

G. Euler-angle distribution of particles contributing to the alternative Pol $II^{AC}$ reconstruction.

H. Gold-standard FSC curve for the final alternative Pol $II^{AC}$ map, with the resolution estimated at the 0.143 FSC criterion.

I. Local-resolution estimation of the final alternative Pol $II^{AC}$ map calculated using CryoSPARC.

J. Three-dimensional reconstruction of the local map encompassing the RPAC1 subunit in alternative Pol $II^{AC}$.

K. Gold-standard FSC curve for the local RPAC1 map, with the resolution estimated at the 0.143 FSC criterion.

Figure S3

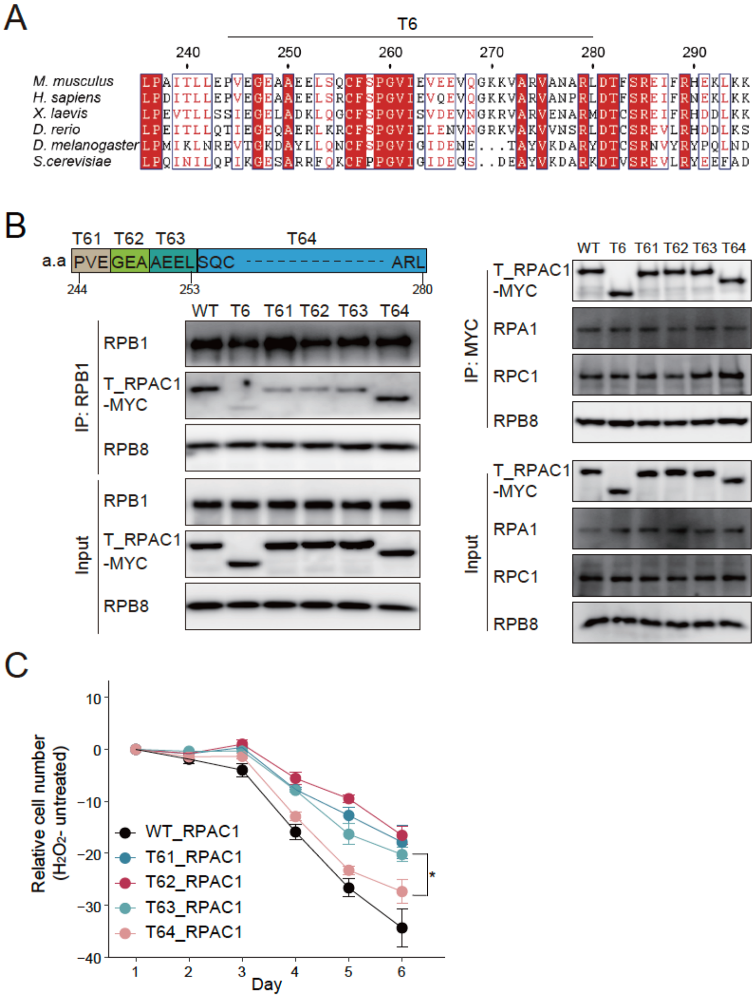



**Figure S3. RPAC1 truncation analysis identifies a region required for Pol II incorporation.**

A. Multiple sequence alignment of the region deleted in T6_RPAC1 from representative model organisms. The alignment was generated using CLUSTALW and visualized with ESPript 3.0. Conserved residues are highlighted in red.

B. Further truncation of the T6_RPAC1 region generated T61-T64_RPAC1 constructs, which were stably rescued with a MYC tag into D_degron mESCs. Western blot analysis of input and anti-RPB1 (left) or anti-Myc (right) immunoprecipitates from cells expressing wild-type (WT) or RPAC1 truncation mutants (T6, T61-T64) with myc tag (T_RPAC1-MYC) following IAA-mediated depletion of endogenous RPB3 and RPAC1. Truncation of T61, T62 or T63 substantially impaired RPAC1 association with RPB1, while having minimal effects on association with RPC1. The experiment was performed with three biological replicates.

C. Wild-type RPAC1 or T61–T64_RPAC1 was stably rescued in RPAC1 degron mESCs, followed by IAA-mediated depletion of endogenous RPAC1. Cell growth under 0.2 mM $H_2O_2$ was assessed relative to untreated conditions over 6 days using a CCK-8 assay. RPAC1 degron mESCs without IAA treatment were included as controls. Each sample was analyzed with two technical replicates per biological replicate and two biological replicates in total. Statistical significance was assessed using two-tailed Student's t-test ($*P < 0.05$).

Figure S4

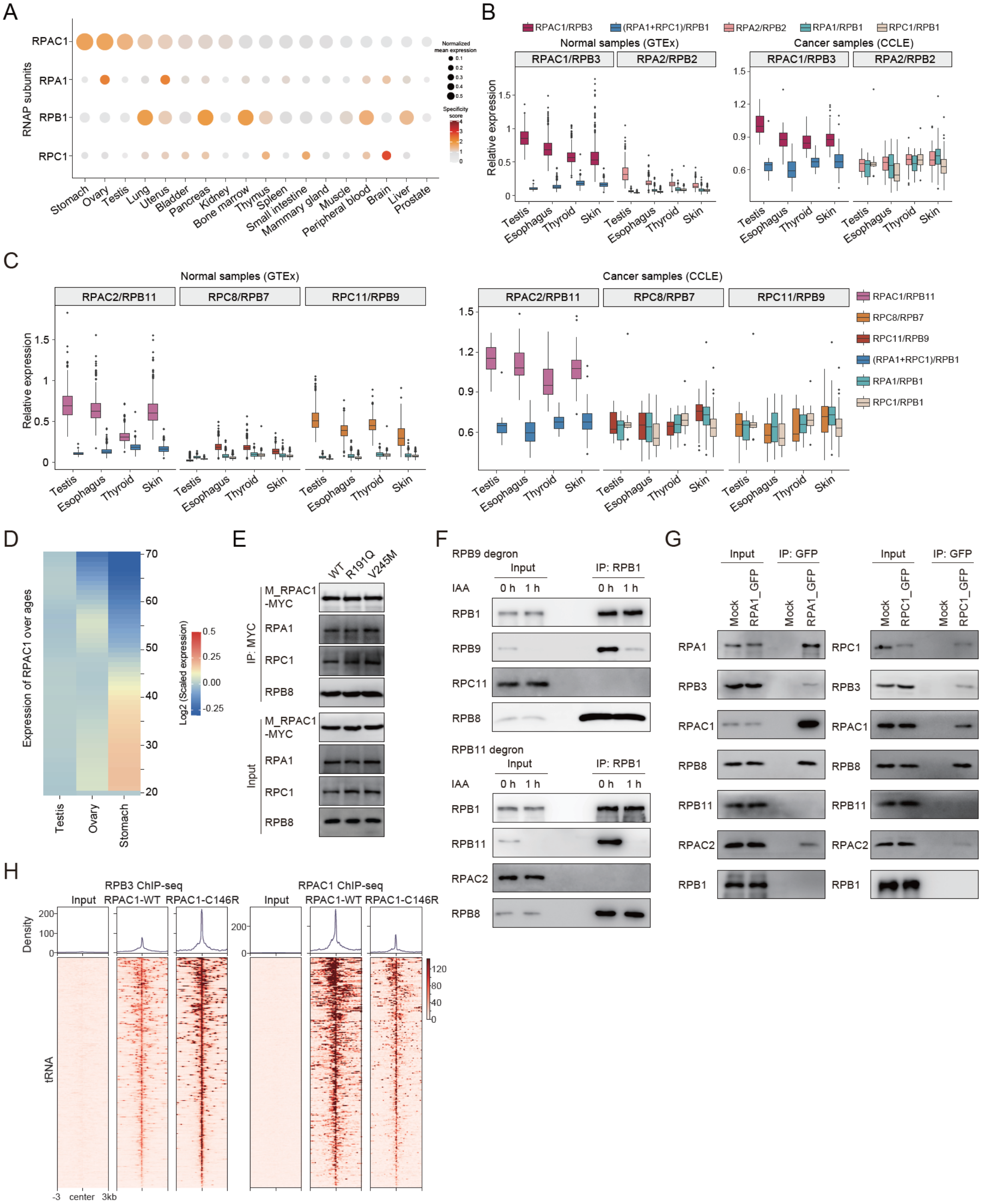



**Figure S4. Tissue expression patterns of RPAC1 and RPB3 suggest potential contexts for polymerase subunit exchange.**

A. Dot plot showing the expression and tissue specificity of RPAC1, RPA1, RPB1 and RPC1 across the indicated tissues from Mouse Cell Atlas single-cell RNA-seq data. Dot size represents normalized mean expression within each group, and color indicates the tissue specificity score.

B. Box plots showing the relative expression ratios of RPAC1/RPB3 and RPA2/RPB2 from two independent datasets: normal tissues from the GTEx dataset (left) and cancer cell lines from the CCLE dataset (right). The ratios of the largest Pol I and Pol III subunits to the corresponding largest Pol II subunit are shown as controls. Tissues are ordered according to the median RPAC1/RPB3 expression ratio.

C. Box plots showing the relative expression ratios of Pol III subunits to their corresponding Pol II subunits occupying analogous structural positions. The ratio of the largest Pol III to Pol II subunits is shown as a control. The center line indicates the median, box limits indicate the upper and lower quartiles, and whiskers extend to 1.5× the interquartile range.

D. Heatmap showing RPAC1 expression across the indicated tissues and age groups.

E. Western blot analysis of input and anti-MYC immunoprecipitates from D_degron mESCs stably expressing wild-type (WT) RPAC1 or the indicated RPAC1 mutants with myc tag (M_RPAC1-MYC) following IAA-mediated depletion of endogenous RPB3 and RPAC1. RPAC1 mutations had minimal effects on interactions with RPA1 or RPC1. RPB8 was examined as a positive control.

F. Western blot analysis of input and anti-RPB1 immunoprecipitates from RPB9- and RPB11-degron mESCs treated with IAA for 0 or 1 h. Depletion of RPB9 or RPB11 did not increase interactions between RPB1 and their Pol III counterparts, RPC11 or RPAC2, respectively, supporting the specificity of RPAC1 incorporation into Pol II.

G. Western blot analysis of input and anti-GFP immunoprecipitates from native chromatin fractions of RPA1-degron mESCs expressing GFP-tagged RPA1 and matched wild-type (Mock) cells, and RPC1-degron mESCs expressing GFP-tagged RPC1 and matched wild-type (Mock) cells.

H. Metaplots and heatmaps showing RPB3 (left) and RPAC1 (right) ChIP-seq signals centered on tRNA loci in RPAC1-WT and RPAC1-C146R mESCs.
